# Odd-Chain Fatty Acids In The Cystic Fibrosis Sputum Metabolome Correlate With Better Lung Function Independently Of Cftr Modulators

**DOI:** 10.64898/2026.12.10.772674

**Authors:** Victoria Agrella, Hansani Karunarathne, Kathryn M. Brave, Marc McClelland, Rabindra Tirouvanziam, Joshua D. Chandler, Doug Conrad, Robert A. Quinn

## Abstract

Cystic fibrosis (CF) causes buildup of thick airway mucus that promotes chronic microbial infection. Sputum biochemical composition remains poorly characterized, particularly in the era of highly effective CFTR modulator therapies. Here, we combined biochemical assays and untargeted metabolomics to characterize CF sputum composition and its associations with lung function and CFTR modulators. We analyzed 88 sputum samples from 64 individuals receiving elexacaftor-tezacaftor-ivacaftor (ETI; n=51 samples) or not receiving ETI (n=37 samples). Sputum protein and amino acid concentrations negatively correlated with lung function, whereas DNA content showed no association. The overall biochemical measurements showed little effect of ETI treatment status and machine learning identified ETI-related pharmaceuticals and unannotated features being the strongest discriminators. In contrast, sputum metabolomic profiles were strongly associated with lung function. Poorer lung function was associated with elevated amino acid concentrations, whereas better lung function was associated with phospholipids containing odd-chain fatty acids (OCFAs), commonly linked to dietary and microbial sources. To investigate their potential origins, we examined OCFA-containing lipids in human neutrophils, blood plasma, and diverse airway bacteria, detecting these lipids across all three. Stable isotope tracing with ¹³C-labeled glucose demonstrated incorporation into OCFA-containing lipids, but without clear evidence of labelling in the fatty acids, consistent with lipid remodeling rather than de novo OCFA synthesis. Together, these findings demonstrate that sputum biochemical composition is strongly associated with lung function, largely independent of ETI treatment status, and highlight a potentially important relationship between OCFAs and lung health that warrants further investigation.

## Introduction

Cystic fibrosis (CF) is a genetic disease caused by mutations in the cystic fibrosis transmembrane conductance regulator (CFTR) gene. These mutations disrupt the ion transport function of the CFTR protein which leads to a complex physiological mechanism of mucus pathology [1]. People with CF (pwCF) have dehydrated, thick and sticky mucus at many body sites where CFTR is expressed, especially the lungs [2]. This thick lung mucus is difficult to clear from impaired mucociliary clearance and leads to chronic polymicrobial airway infections [1]. These polymicrobial infections are diverse and include some well recognized opportunists such as *Pseudomonas aeruginosa*, *Staphylococcus aureus* and many others. The lungs of pwCF are co-colonized by upper airway commensals that interact with opportunistic pathogens to create a persistent, infectious milieu that promotes intense inflammation and lung function decline [3,4]. PwCF battle these lung infections throughout their lifetime and a principal cause of mortality from the disease is complications from lung infection.

However, prospects of improved quality of life and reduced infectious load are a current and future reality for pwCF due to the recent approval of a novel suite of drugs called highly effective CFTR modulators. One triple therapy, comprising the three drugs elexacaftor-tezacaftor-ivacaftor (ETI), has shown promise since its approval by many regulatory boards worldwide [5]. The ETI components interact with CFTR in mostly unknown ways but result in significant lung function improvement and symptom reduction, including lower intensity inflammation, fewer exacerbations, less sputum production and pathogen load [5,6]. Even though ETI is approved for approximately 90% of pwCF in the United States, there are still many individuals not eligible for treatment who require special care and continued attention. For those who are eligible, it has been a revolutionary therapeutic creating prospects for longer and healthier lives. However, the consequences of ETI treatment on lung infection and mucus physiology *in vivo* remain poorly understood, especially since one of the major effects of treatment is the reduction in sputum production [7,8], making measuring lung biochemistry and microbiology in airway secretions more logistically challenging [9].

Recent metabolomic studies of CF sputum have demonstrated that it is a complex biological matrix composed of mucin glycoproteins, extracellular DNA, proteins, amino acids, microbial metabolites, and numerous therapeutic compounds [10–13]. Many of these biomolecules are derived from the intense neutrophilic inflammation that characterizes CF lung disease, as polymorphonuclear neutrophils (PMNs) infiltrate the airways in response to chronic bacterial infection. Multiple studies examining the effects of ETI on the lung microbiome have reported significant reductions in pathogen burden; however, persistence of canonical CF pathogens remains evident in many individuals despite treatment [7,14–16]. In contrast, relatively little is known about how ETI alters the biochemical composition of sputum and airway mucus *in vivo*, beyond observations from controlled epithelial cell studies. Although sputum collection has become increasingly challenging in the ETI era due to reduced production, defining ETI-associated changes in airway biomolecules remains critical for understanding the mechanisms underlying the clinical benefits of CFTR modulators. Such studies will also provide important insight into the evolving airway environment and the future infectious landscape of pwCF.

Here we performed deep LC-MS/MS metabolomics to characterize the biochemical constituents of sputum of pwCF on ETI. This analysis included targeted measurements of amino acids, DNA and protein and untargeted metabolomics profiling. Surprisingly, there was little change in the sputum metabolome based on ETI therapy status, instead, lung function metrics drove most of the data variation with phospholipids containing odd-chain fatty acids strongly correlating with better lung function.

## Methods

### Sample collection

Sputum samples were obtained from adults with CF (≥18 years of age) during routine clinical visits at two independent CF care centers (patient characteristics are provided in Table 1). Eligible participants were adults capable of producing sputum spontaneously and included those prescribed elexacaftor/tezacaftor/ivacaftor (ETI) at the time of sampling and those who were not prescribed this CFTR modulator therapy (including samples collected prior to ETI approval by FDA in 2019) but may have been on any other therapeutic. Some patients provided more than one sample but 48 of the total n=64 subjects provided only one sputum (Table S1). The collection of samples from the University of California San Diego Adult Cystic Fibrosis Center was approved by the UC San Diego Human Research Protections Program Institutional Review Board (Protocol #160078 and #804270). Sample collection at the Spectrum Health Adult Cystic Fibrosis Clinic in Grand Rapids, Michigan, was approved by the Spectrum Health Human Research Protection Program Office of the Institutional Review Board IRB (#: CHW 2017-198). UCSD served as the parent IRB for project oversight. PMNs from peripheral blood were collected and isolated from n=3 healthy donors under the Emory University Institutional Review Board (Protocol # 2025P010813).

**Table 1.**
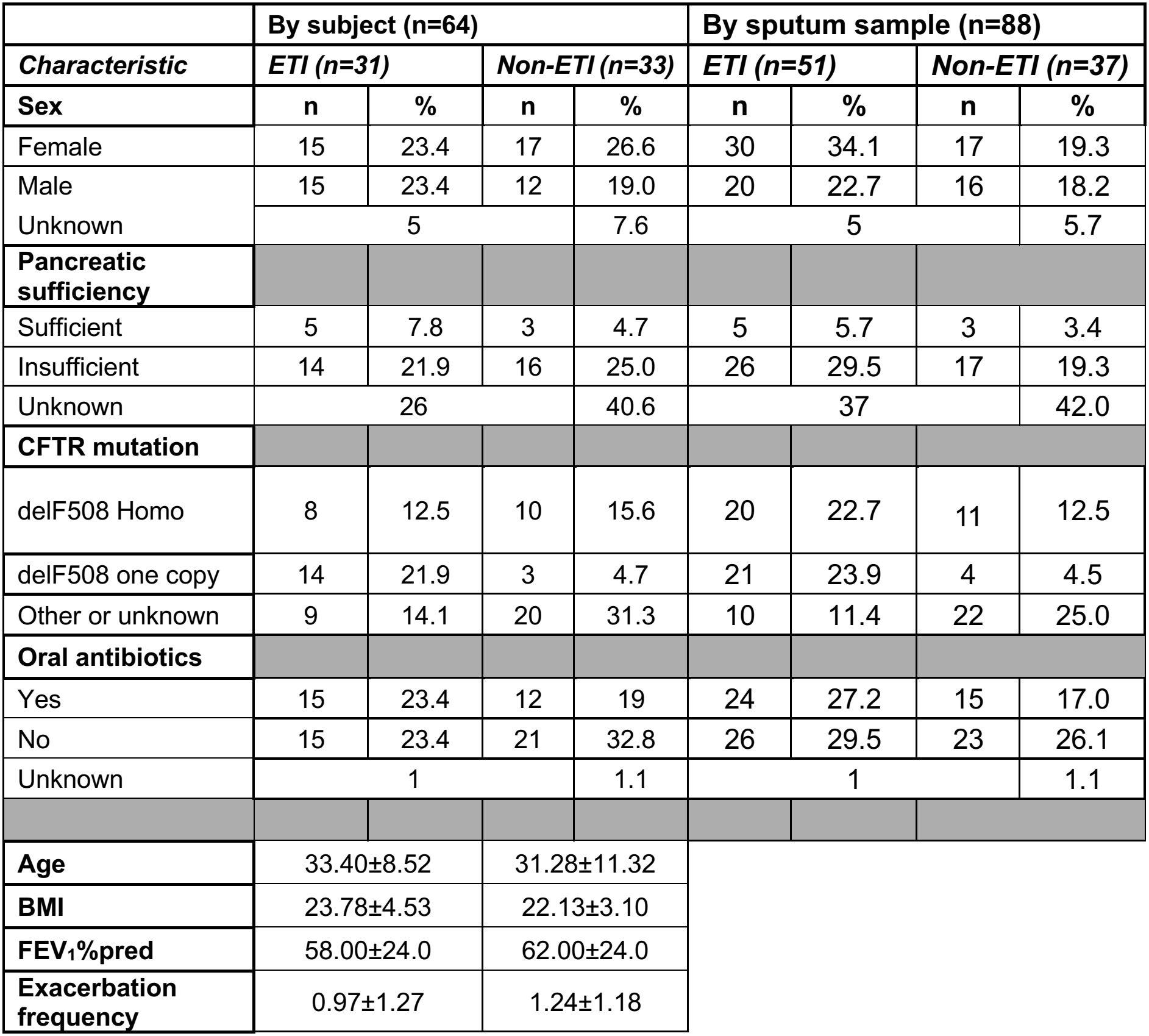
Clinical and demographic characteristics of subjects (full sample set n=88) grouped by patients taking ETI (n=31) and patients not taking ETI (n=33). Data include subject details on sex, pancreatic sufficiency, type and number of CFTR mutations present in all subjects, clinical microbiology, and antibiotics detected. Further characteristics noted include average age, body mass index (BMI), forced expiratory volume (FEV_1_%pred) as a percentage of total expected expiratory volume, and chronic bacterial infection exacerbation frequency per year.

|  | **By subject (n=64)** |  |  |  | **By sputum sample (n=88)** |  |  |  |
| ***Characteristic*** | ***ETI (n=31)*** |  | ***Non-ETI (n=33)*** |  | ***ETI (n=51)*** |  | ***Non-ETI (n=37)*** |  |
| **Sex** | **n** | **%** | **n** | **%** | **n** | **%** | **n** | **%** |
|---|---|---|---|---|---|---|---|---|
| Female | 15 | 23.4 | 17 | 26.6 | 30 | 34.1 | 17 | 19.3 |
| Male | 15 | 23.4 | 12 | 19.0 | 20 | 22.7 | 16 | 18.2 |
| Unknown | 5 |  |  | 7.6 | 5 |  |  | 5.7 |
| **Pancreatic sufficiency** |  |  |  |  |  |  |  |  |
| Sufficient | 5 | 7.8 | 3 | 4.7 | 5 | 5.7 | 3 | 3.4 |
| Insufficient | 14 | 21.9 | 16 | 25.0 | 26 | 29.5 | 17 | 19.3 |
| Unknown | 26 |  |  | 40.6 | 37 |  |  | 42.0 |
| **CFTR mutation** |  |  |  |  |  |  |  |  |
| delF508 Homo | 8 | 12.5 | 10 | 15.6 | 20 | 22.7 | 11 | 12.5 |
| delF508 one copy | 14 | 21.9 | 3 | 4.7 | 21 | 23.9 | 4 | 4.5 |
| Other or unknown | 9 | 14.1 | 20 | 31.3 | 10 | 11.4 | 22 | 25.0 |
| **Oral antibiotics** |  |  |  |  |  |  |  |  |
| Yes | 15 | 23.4 | 12 | 19 | 24 | 27.2 | 15 | 17.0 |
| No | 15 | 23.4 | 21 | 32.8 | 26 | 29.5 | 23 | 26.1 |
| Unknown | 1 |  |  | 1.1 | 1 |  |  | 1.1 |
| **Age** | 33.40±8.52 |  | 31.28±11.32 |  |  |  |  |  |
| **BMI** | 23.78±4.53 |  | 22.13±3.10 |  |  |  |  |  |
| **FEV<sub>1</sub>%pred** | 58.00±24.0 |  | 62.00±24.0 |  |  |  |  |  |
| **Exacerbation frequency** | 0.97±1.27 |  | 1.24±1.18 |  |  |  |  |  |

### Extraction of polar and non-polar metabolites from sputum samples

Frozen sputum samples were thawed on ice, and 200 µL of each sample was transferred into 1.7 mL Axygen microcentrifuge tubes (Axygen MCT-175-L-C). Metabolites were extracted by adding 500 µL of ice-cold methyl tert-butyl ether (MTBE): methanol (3:1, v/v). Samples were vortexed briefly and stored at -80 ^°^C overnight to enhance extraction efficiency. The following day, samples were vortexed, sonicated in an ice-cold water bath sonicator for 10 min, and maintained on ice throughout the extraction process. Phase separation was induced by adding 300 µL of water:methanol (175:125, v/v) containing isotopically labeled amino acid internal standards (IS). A labeled amino acid IS mix containing 20 amino acids (Sigma-Aldrich, St Louis, MO, USA) was added to all samples at a final concentration of approximately 2 µM per amino acid. Samples were vortexed thoroughly for 20 s, incubated at -20 ^°^C for 1.5 h, and centrifuged at 17,000 g for 10 min. The upper organic phase was transferred into new Axygen tubes and centrifuged again at 17,000 g for 5 min to remove any residual debris. The clarified lipid extract was transferred into a pre-weighed glass vials and stored at -80 ^°^C until drying under nitrogen gas. Dried lipid extracts were reconstituted in 250 µL of isopropanol:acetonitrile:water (2:1:1, v/v/v) containing 1.5 µM diacylglyceryl-N,N,N-trimethylhomoserine (DGTS) injection standard prior to spectral acquisition. The lower aqueous phase was centrifuged at 17,000 g for 10 min, and 700 µL of the supernatant was transferred into pre-weighed Axygen tubes. Polar extracts were stored at -20 ^°^C prior to drying under nitrogen gas and subsequently reconstituted in 500 µL of acetonitrile:water (90:10, v/v) until spectral acquisition. All solvents used for the extractions were HPLC-grade.

### Protein and DNA extractions

After extraction for mass spectrometry analysis, samples were spun down at 10,000 x g for 1 minute. Any supernatant left was carefully removed from sample pellets. Pellets were suspended in 200 µL of phosphate-buffered saline (PBS) and manually homogenized using sterilized disposable pestles for 2 minutes or until a uniform consistency was observed. The solution was then split evenly into two 100 µL homogenate aliquots. A Bradford assay was performed on one homogenate using the Pierce™ Bradford Protein Assay Kit (Thermo Fisher Scientific, Catalog No. 23200). DNA extraction was performed on the second pellet homogenate using a ZymoBIOMICS™ DNA Miniprep Kit (Catalog No. D4300). Nanodrop was used to quantify the amount of DNA present in the samples. Final calculated protein and DNA concentrations were multiplied by two to account for the sample having been halved.

### Mass spectrometry data acquisition

Mass spectrometry analyses were performed using a Thermo Scientific Q-Exactive Quadrupole-Orbitrap mass spectrometer coupled to a Vanquish ultra-high-performance liquid chromatography (UHPLC) system (Thermo Fisher Scientific, MA, USA). Each sputum sample was analyzed by four LC-MS/MS methods by use of positive and negative ion mode for both the polar and non-polar fractions resulting in four LC-MS/MS data files per sample. The organic fraction, enriched for lipids and other non-polar metabolites, was analyzed using reverse-phase liquid chromatography on an Acquity UPLC BEH C18 column (130 Å, 1.7 µm, 2.1 × 100 mm; Waters, MA, USA). Fitted with a VanGuard pre-column (Acquity UPLC BEH C18, 130 Å, 1.7 µm, 2.1 × 5 mm; Waters). Chromatographic separation was performed at 55 ^°^C with a flow rate of 0.4 mL/min. Mobile phase A consisted of acetonitrile:water (60:40, v/v) containing 10 mM ammonium formate and 0.1 % formic acid, while mobile phase B consisted of isopropanol:acetonitrile (90:10, v/v) with the same additives. Lipids were separated using a 20 min gradient beginning at 20% B and increasing stepwise to 90-99% B prior to column re-equilibration. The aqueous fraction, enriched for polar metabolites, was analyzed using hydrophilic interaction liquid chromatography (HILIC). Chromatographic separation was carried out on an Acquity UPLC BEH amide HILIC column (1.7 µm, 2.1 × 100 mm; Waters) fitted with a VanGuard pre-column (1.7µm, 2.1 x 100 mm, Waters) and maintained at 40 ^°^C with a flow rate of 0.3 mL/min. Mobile phase A consisted of water:acetonitrile (90:10, v/v) containing 10 mM ammonium acetate and 0.1 % ammonium hydroxide, while mobile phase B consisted of acetonitrile:water (90:10, v/v) containing the same additives. Polar metabolites were separated using a 15-min gradient beginning at 100 % B, decreasing stepwise to 50 % and subsequently to 20 % B to improve separation of highly polar compounds, followed by re-equilibration to initial conditions. For both HILIC and reverse-phase analyses, 10 µL of sample was injected and data were acquired in both positive and negative electrospray ionization (ESI) modes. Full MS^1^ survey scans were collected at a resolution of 35,000 with a maximum injection time of 100 ms. The automatic gain control (AGC) target was maintained to 3 × 10⁶ and 1 × 10⁶ while the scan ranges were 200–1500 m/z and 70-1000 m/z for lipid and polar metabolite analysis, respectively. Data-dependent MS^2^ spectra were acquired for the top five precursor ions detected in each full MS survey scan. Quality control (QC) samples were prepared by pooling 25 µL aliquots from each study sample separately for polar and lipid analyses. QC samples were analyzed periodically throughout the LC-MS/MS sequence to monitor instrument stability, chromatographic consistency, and analytical reproducibility.

Amino acid quantification was performed simultaneously during the HILIC chromatography run using external calibration curves prepared from unlabeled amino acid standards analyzed alongside study samples. Calibration standards ranged from 0.012 to 50 µM and were prepared in acetonitrile:water containing isotopically labeled amino acid internal standards at a final concentration of 2 µM.

For metabolomics of PMN lipids, chromatography using a Vanquish Horizon Binary ultrahigh performance liquid chromatography system was done using an iHILIC-(P) Classic column (HILICON), and samples were pumped at 0.2 mL/min for 14.5 min with a gradient of 15 mM ammonium acetate (mobile phase A, pH 9.4) and acetonitrile (mobile phase B). Elutant was introduced by ESI with positive and negative ionization modes (2.5 µL per injection). Metabolomic data acquisition was done with a Q Exactive High Field Orbitrap mass spectrometer (120,000 full-width at half-maximum resolution, scan range of 75-825 *m/z*, 1×10^6^ ion gain control, and maximum injection time of 200 ms) (UHPLC-MS, Thermo Fisher Scientific). Samples were randomized and loaded along with blanks, pooled sample controls, and pooled plasma internal controls (SRM 1950) to monitor system performance.

### Targeted metabolomics of PMN lipids

PMNs were isolated using immunomagnetic negative selection (StemCell Technologies #19666). Following isolation, PMNs were resuspended at 1×10^6^/mL in RPMI without glucose (Corning #45001-110) plus 10 mM of either normal D-glucose (CLM-4819-1) or U-^13^C glucose (CLM-1396), or alternatively, PMNs were resuspended in RPMI without glutamine (Sigma-Aldrich #R0883) supplemented plus 2 mM of either normal L-glutamine (Sigma-Aldrich #49419) or U-^13^C glutamine (CIL #CLM-1822-H). PMNs were treated with 4 µM etomoxir (carnitine palmitoyl-transferase 1A inhibitor, Agilent #103260-100) or media vehicle control and were stored at normoxic (21% O_2_) or hypoxic (5% O_2_, Coy Hypoxic Glove Box) conditions at 37 °C and 5% CO_2_ for 10 h. PMNs were then lysed and metabolites were extracted with 500 µL 2:2:1 acetonitrile:methanol:H_2_O + 0.3% formic acid (v/v) with 1 µg/ml d5-hippurate internal standard. After 5 min, formic acid was neutralized with addition of 1.5% (final) w/v ammonium bicarbonate. Samples were vortexed and remained on ice for 30 min before centrifuging (20,000 *g*, 10 min, 4 °C). Extracts were collected and stored at -80 °C until data collection. Protein pellets were retained and dissolved in 100 mM Tris plus 1% SDS for 1 h at 45 °C. Total protein was measured using BCA assay (Fisher #PI23225) to calculate extract protein equivalents. One-hundred µg of protein equivalent was transferred from the initial metabolite extract and this was dried down at -4 °C, before resuspension in 2:2:1 acetonitrile:methanol:H_2_O (0.1 ml). This extract was used for LC-MS analysis as described above.

### Data processing

Raw data files (.raw) for metabolomics were converted to the .mzXML format and processed in MZmine (v 4.4.3) for feature detection, alignment, and quantification. All feature tables were cleaned and processed after MZmine buckettable generation. To remove features found in blank samples the mean abundance ratio of each sample was calculated in blanks and sputum samples, and the feature was kept only if this mean was more 3x the blank abundance.

The metabolome data was further processed using quality control (QC) variation calculations, such that any feature with a coefficient of variation (SD/Mean) x 100%) more than 30% was removed to help remove noisy features and those with poor peak shapes.

Amino acid quantification was performed using Xcalibur Quan Browser software (Thermo Fisher Scientific) based on analyte-to-internal standard peak area ratios and linear regression analysis of the calibration standards, followed by downstream analysis and data visualization using R statistical software (v 4.5.0).

Thermo .raw files containing metabolomic data for isotopically labeled PMNs were processed using Skyline [17] for feature detection, metabolite annotation, and peak area quantification based on accurate mass and retention time of known chemical standards. All peaks detected were within 5 ppm mass accuracy and 0.5 min of predicted retention time. IsoCor using Anaconda Prompt was used to correct raw MS peak areas for naturally occurring isotopes based on purity of the isotopic tracer, resulting in isotopologue distributions and relative isotopologue fractions. Results were visualized using JMP v. 19.1.3 (SAS Institute, NC, USA).

### Statistical analysis

Macromolecule biochemical and amino acid concentration data was tested against ETI status with the Student’s t-test and against FEV_1_%_pred_ using the Spearman’s rank correlation. Random forests (RF) classifications and regressions were used to assess the metabolomic data trends with ETI status, elexacaftor abundance, and FEV_1_%_pred_ for each of the four LC-MS datasets (lipid positive/negative, polar positive/negative). RF was run in R with 500 trees for each dataset. The out-of-bag error metric was reported for categorical and % variance explained reported for the numerical values. After RF analysis variables of importance were reported to rank metabolite features based on their mean decrease in Gini (classification) and increase in node purity (regression). Follow up testing of lipid abundance data with FEV_1_%_pred_ was performed using the Spearman’s rank correlations and p-values were calculated from a linear mixed model using the Wald’s z-test and patient as a random effect, these p-values were Benjamini-Hochberg corrected for each lipid tested (n=11).

## Results

### Study population

This study was designed as a cross-sectional collection of sputum samples from pwCF (n=64) administered ETI compared to those not known to be taking this CFTR modulator therapy. Sputum samples were expectorated from subjects in their respective clinics, stored frozen, and then subjected to LC-MS/MS analysis. Some patients produced more than one sample for this study (Table S1) making the total sputum sample size n=88 sputa. This includes subjects that produced a sample prior to ETI approval in 2019 and after FDA approval regardless of treatment category. The only criteria for inclusion in the study were a diagnosis of CF, the recorded administration of ETI to the subject at the time of sample collection, and an age above 18 years. This was validated in the metabolomics data itself, where elexacaftor, the unique component of the triple therapy ETI, was never detected in any subjects that were recorded as not taking the drugs. However, it was absent from 6 sputum samples that were categorized as being on therapy (Supplemental Fig. S1). Considering this finding, our analysis included both the clinical categorization as administered ETI by tending physician and the levels of the drug detected in the actual sputum sample itself. Demographics and clinical data of our study population is shown in Table 1.

### Sputum biomolecules and amino acid concentrations reflect lung function but not ETI status

We directly measured total protein, total DNA content and all proteinaceous amino acids in the sputum samples for comparison between those on ETI or not and lung function. The DNA content of sputum did not differ between CFTR modulator groups and had no association with lung function (Fig. 1a). However, when partitioned by lung function groups (those above or below FEV_1_%_pred_ of 50), DNA content was found to be higher in the treated group and vice versa in the ETI naïve group (Fig. 1b). Total protein content was not different between ETI treatment groups but had a negative correlation with lung function (Fig. 1c,d). Targeted mass spectrometry measurements of amino acid in sputum showed negative correlations for all individual proteinaceous amino acids with statistical significance for these associations (p<0.05) found for arginine, aspartic acid, asparagine, glutamate, glutamine, isoleucine, phenylalanine, tryptophan, and tyrosine (Fig. 1e-h; Figure S2). There were no differences in the concentration of any amino acid by ETI status.

**Figure 1.**
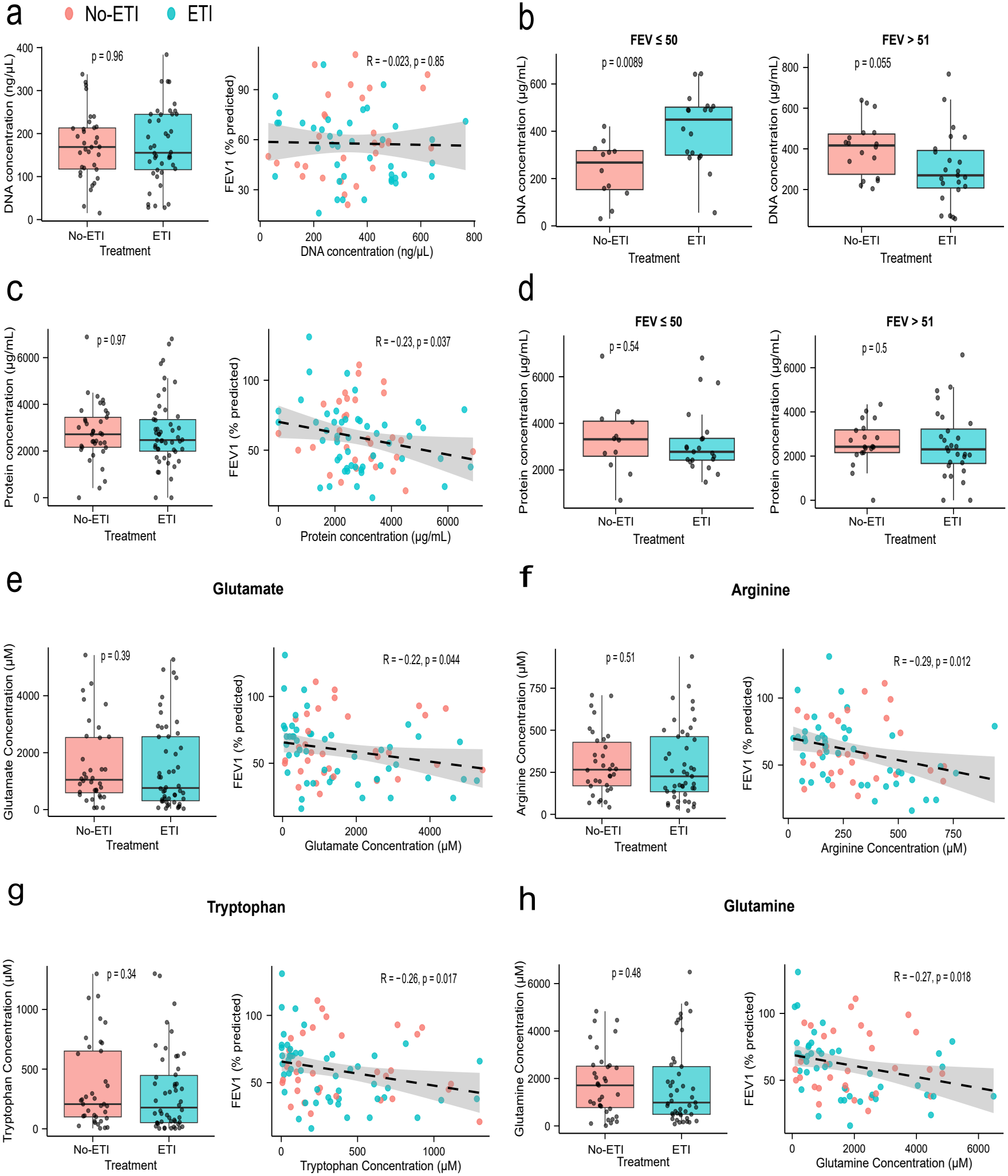
Sputum biochemical composition is associated with lung function but shows limited differences by ETI treatment status. Sputum DNA (a) and protein (c) concentrations were compared between individuals receiving ETI and those not receiving ETI and assessed for correlations with FEV_1_%_pred_. DNA (b) and protein (d) concentrations were further compared between treatment groups stratified by lung function. Sputum concentrations of glutamate (e), arginine (f), tryptophan (g), and glutamine (h) were quantified by targeted LC-MS and assessed for associations with ETI treatment status and FEV_1_%_pred_. Each point represents an individual sputum sample, with pink indicating no ETI treatment and cyan indicating ETI treatment. Boxplots show the median and interquartile range. Dashed black lines represent fitted regression trends, with gray shading indicating 95% confidence intervals. Differences between treatment groups were assessed using Student’s t-tests, and associations with lung function were assessed using Spearman’s rank correlation. Correlation coefficients (ρ) and corresponding p-values are indicated in each panel.

### CF sputum metabolome correlates with lung function decline with only subtle effects of ETI

We used a machine learning RF classification and regression approach to characterize the different untargeted LC-MS datasets and their association with either lung function decline (RF regression), clinical administration of ETI (RF classification) or the abundance of elexacaftor in the metabolome data (RF regression). The lipidome positive data, which contained 6,250 features after cleaning and processing, had the strongest associations with any of these clinical parameters (Table 2). The RF classification based on clinical records of ETI administration at the time of sample collection resulted in an out-of-bag (OOB) error of 17.5%, indicating that the metabolome data could reasonably predict this categorical parameter. Regression analysis on the peak area abundance of elexacaftor in the metabolome data itself greatly increased predictive power to 88.47% of variance explained. This dropped to 81.43% with the removal of the feature representing Elexacaftor in the dataset, indicating the metabolome data still reflected the presence of this molecule in sputum after its removal. Lung function also showed a significant amount of variance explained in the metabolome data, reaching 35.07% in the lipid positive dataset. Overall, this RF analysis indicated the recorded clinical administration of ETI to each patient had a small effect on the metabolome data that was increased when regressing against the abundance of elexacaftor in the data itself and that the lung function was a more significant driver of metabolome variation in CF sputum. This analysis also showed that the dataset with the strongest association to parameters of interest was the lipid data in positive mode, which was therefore the focus of subsequent analysis hereafter.

**Table 2.** RF classification and regression results of metabolome data based on ETI or lung function. OOB = out-of-bag error.

|  | **ETI OOB%** | **Elexacaftor abundance variance explained** | **FEV<sub>1</sub>%<sub>pred</sub><br>variance explained** |
|---|---|---|---|
| Lipid positive | 17.50 | 88.47 | 35.07 |
| Lipid negative | 32.56 | 29.27 | 29.34 |
| Polar positive | 31.82 | 27.26 | 18.03 |
| Polar negative | 34.08 | 62.12 | 24.08 |

### Metabolites associated with ETI

When classifying the untargeted data by ETI status, the strongest predictors were ETI itself, various unknown features, and some manually identified metabolized products of ETI components. Across the dataset, despite the depth and breadth of metabolites detected, there were very few annotated molecules that were differentially abundant between those on ETI or those not on drug, except for the actual elexacaftor molecules themselves and other derivatives (Table S2). Elexacaftor abundance in sputum according to ETI treatment is shown in Figure S1. In fact, the only other annotated metabolite in the top 60 variables of importance was ivacaftor (Table S2). This finding and the high overall error rate of the RF classification led to the conclusion that ETI had little effect on the metabolome data and limited further analysis.

### Metabolites associated with lung function

We used variable importance plots (VIPs) from the RF regression with FEV_1_%_pred_ to rank the metabolites that best correlated with lung function in the lipid positive data. The VIPs were enriched in phosphatidylcholine lipids (PCs), with the top ranked metabolite being a PC with 15:0/16:0 fatty acyl chains (Table S3). This represents an unusual phospholipid with an odd chain fatty acid (OCFA), 15:0, that led to further investigation of the lipids ranked in the VIP and the discovery of many more PC-OCFAs. Validation of the OCFA in the PC lipid was made by analysis of the negative mode MS/MS spectra from the same samples (Figure S3). Patients with better lung function showed a statistically significantly positive correlation with the presence of PCs with OCFAs regardless of the presence of ETI. This study found that all six identified PCs with OCFAs showed a significant positive association with a higher FEV_1_%_pred_ that was statistically significant (Fig. 2a-d, Table S3, S4).

**Figure 2.**
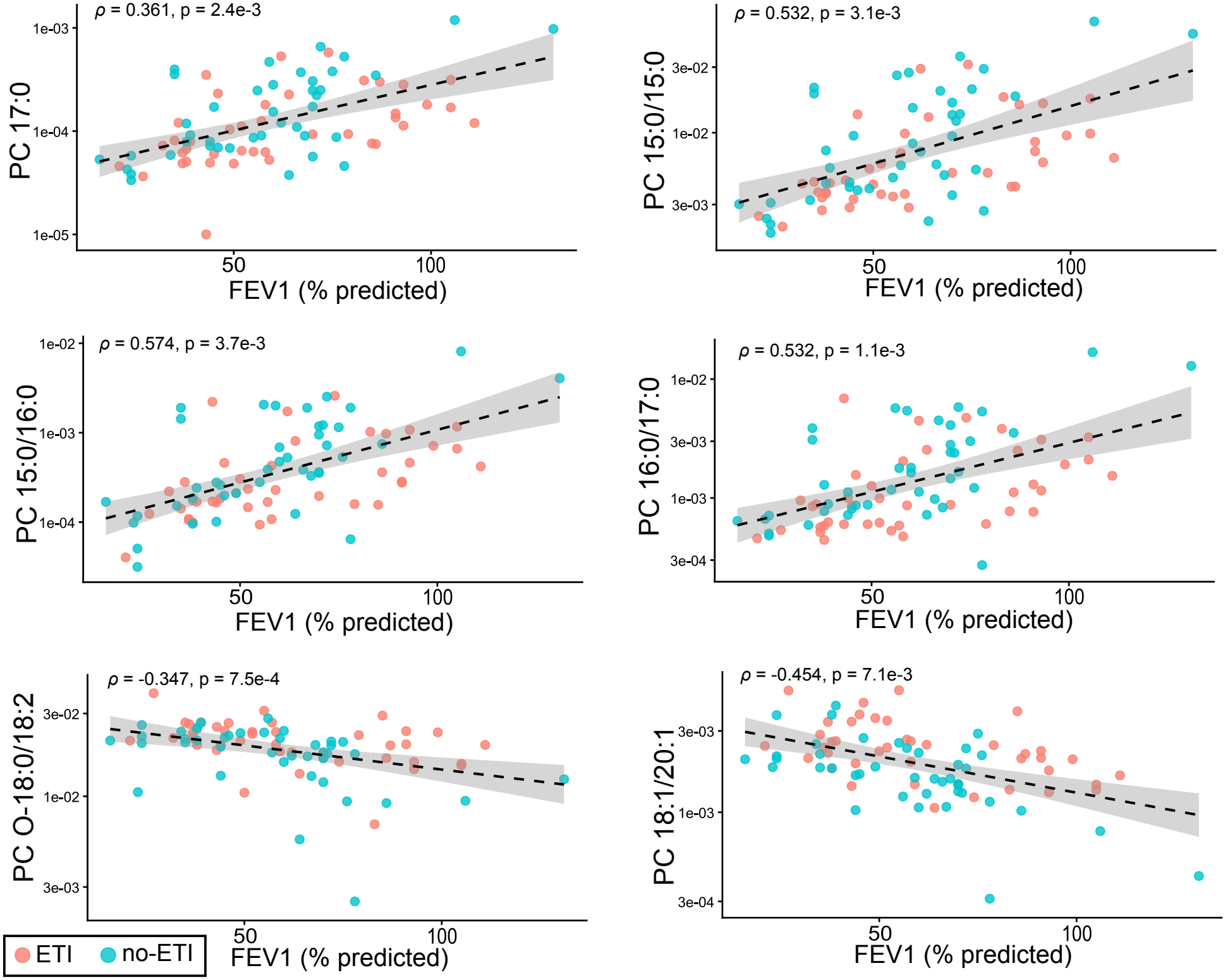
Odd-chain fatty acid-containing phosphatidylcholines in CF sputum are positively associated with lung function. Scatterplots show the relationship between the relative abundance of selected phosphatidylcholine (PC) species and lung function, measured as FEV_1_%_pred_. Lipids containing odd-chain fatty acids (top and middle rows) were positively associated with FEV_1_%_pred,_ whereas representative even-chain fatty acid-containing PCs (bottom row) exhibited negative associations. Each point represents an individual sputum sample, colored according to ETI treatment status (pink, ETI; cyan, no ETI). Lipid relative abundances are displayed on a logarithmic scale. Dashed black lines represent fitted regression trends, with gray shading indicating 95% confidence intervals. Correlation coefficients (ρ) and associated p-values from a linear mixed model are indicated in each panel.

In contrast to the odd-chain fatty acids, we found a significant negative correlation between the abundance of many even-chain length PCs and lung function (Fig. 2, Table S3). This included PC16:2/20:0 (Spearman ⍴= -0.46, mixed effects p=3.7 x 10^-3^), PC O-18:0/18:2 (Spearman ⍴= - 0.35, mixed effects p=2.4 x 10^-3^), PC18:0/20:3 (Spearman ⍴= -0.492, mixed effects p=7.1 x 10^-3^), PC 18:1/20:1(Spearman ⍴= -0.45, mixed effects p=7.1 x 10^-3^) and PC 18:1/24:1 (Spearman ⍴= -0.49, mixed effects p=2.4 x 10^-3^). The ratio between the most abundant PC-ECFA (PC-16:0/18:1) to the most abundant PC-OCFA (PC-15:0/15:0) was found to be 6.40 +/- 4.84-fold, indicating PC-OCFAs were significant components of the lipidome at lower, but similar abundances to typical PC-ECFAs. The mean total relative abundance of PC-OCFAs was 4.00% +/-1.45% of the total lipidome across the samples. Other metabolites with strongly negative correlations with lung function included the bile acids glycooursocholic acid (lipid positive, Spearman ⍴= -0.47, p=7.5 x 10^-6^), glycocholic acid (lipid positive, Spearman ⍴= -0.33, p=2.4 x 10^-3^), kynurenine (HILIC positive, Spearman ⍴= -0.41, p=1.6 x 10^-4^) and tryptophan (HILIC positive, Spearman ⍴= -0.35, p=7.1 x 10^-4^).

### Mapping PC-OCFAs to bacterial and human cell sources

Due to the interesting positive associations between PC-OCFAs and lung function found in the metabolomics data we attempted to identify cellular sources of these molecules by performing LC-MS analysis of various lung disease related sample types. These included bacterial cultures, initially isolated from the lungs of pwCF and peripheral blood PMNs from healthy donors. The bacteria isolated from clinical CF sputum samples for this study were diverse, including known pathogens of the CF lung, such as *S. aureus* and *P. aeruginosa*, but also commensal airway microbes (Table 3). LC-MS/MS analysis and spectral matching revealed that the PC-OCFAs positively correlated with lung function in this study were also detected in the lipidome of airway bacterial isolates. However, detection of the lipids was sporadic and did not map to specific species or aerobic or anaerobic conditions. Virtually all species analyzed produced at least one PC-OCFA, except some isolates of *S. aureus* and *Streptococcus* (Table 3).

**Table 3.** PC-OCFAs from CF lung isolates. Species grown and analyzed via LC/MS for presence of three PC-OCFAs. Table includes isolate species name, the media said isolate was grown on, mode of respiration, and whether specific PCs were found to be present in the sample. Categories are colored for ease of visualization.

| **Media** | **Species** | **Aerobic/anaerobic** | **PC-OCFA 15.0/15.0** | **PC-OCFA 15.0/16.0** | **PC-OCFA 16.0/17.0** |
|---|---|---|---|---|---|
| PIA | *Pseudomonas aeruginosa* | aerobic | Not present | Not present | Not present |
| PIA | *Pseudomonas aeruginosa* | aerobic | Present | Present | Present |
| RCM | *Achromobacter ruhlandii* | aerobic | Present | Present | Present |
| RCM | *Achromobacter dentrificans* | aerobic | Present | Present | Present |
| MSA | *Staphylococcus aureus* | aerobic | Not present | Present | Present |
| MSA | *Staphylococcus aureus* | aerobic | Not present | Not present | Present |
| MSA | *Staphylococcus aureus* | aerobic | Not present | Not present | Not present |
| MSA | *Staphylococcus aureus* | aerobic | Not present | Not present | Present |
| MSA | *Staphylococcus aureus* | aerobic | Not present | Not present | Present |
| MSA | *Staphylococcus aureus* | aerobic | Not present | Not present | Present |
| MSA | *Staphylococcus aureus* | aerobic | Not present | Present | Not present |
| MSA | *Staphylococcus aureus* | aerobic | Present | Present | Not present |
| MSA | *Staphylococcus aureus* | aerobic | Present | Present | Not present |
| MSA | *Staphylococcus aureus* | aerobic | Not present | Not present | Not present |
| MSA | *Staphylococcus aureus* | aerobic | Present | Not present | Not present |
| MSA | *Staphylococcus epidermidis* | aerobic | Not present | Not present | Not present |
| RCM | *Streptococcus salivarius* | aerobic | Present | Present | Not present |
| RCM | *Streptococcus sanguinis* | aerobic | Present | Not present | Not present |
| RCM | *Streptococcus gordonii* | aerobic | Present | Present | Not present |
| RCM | *Veillonella atypica* | anaerobic | Not present | Not present | Not present |
| RCM | *Veillonella atypica* | anaerobic | Not present | Present | Not present |
| RCM | *Veillonella dispar* | anaerobic | Not present | Not present | Not present |
| RCM | *Streptococcus australis* | anaerobic | Present | Present | Present |
| RCM | *Streptococcus oralis* | anaerobic | Present | Not present | Not present |
| RCM | *Streptococcus oralis* | anaerobic | Not present | Present | Not present |
| RCM | *Limosilactobacillus fermentum* | anaerobic | Not present | Not present | Present |
| RCM | *Limosilactobacillus fermentum* | anaerobic | Not present | Present | Not present |
| MSA | *Staphylococcus epidermidis* | anaerobic | Not present | Not present | Present |
| MSA | *Staphylococcus epidermidis* | anaerobic | Not present | Present | Present |
| MSA | *Staphylococcus epidermidis* | anaerobic | Present | Present | Present |
| RCM | *Granulicatella adiacens* | anaerobic | Not present | Present | Not present |

Investigation of freshly isolated peripheral blood PMNs, short-term (10 h) lab cultured PMNs, as well as human blood plasma (NIST Standard Reference Material 1950), revealed that many PC-OCFAs could be detected in human samples without stimulation, although they were consistently lower abundance relative to similar even-chain species (Fig. 3a). Notably, LysoPC-OCFAs were detected in the SRM 1950 plasma and in PMNs, which may be consistent with the importance of LysoPCs in PMN cell signaling [18]. Lipid levels were relatively consistent in cultured PMNs compared to freshly isolated ones, suggesting stable lipid populations during the period of culture. More overall lipids were detectible in PMN that were cultured in hypoxic atmosphere than room air, which may be consistent with the observation that hypoxia delays PMN apoptosis [19].

**Figure 3.**
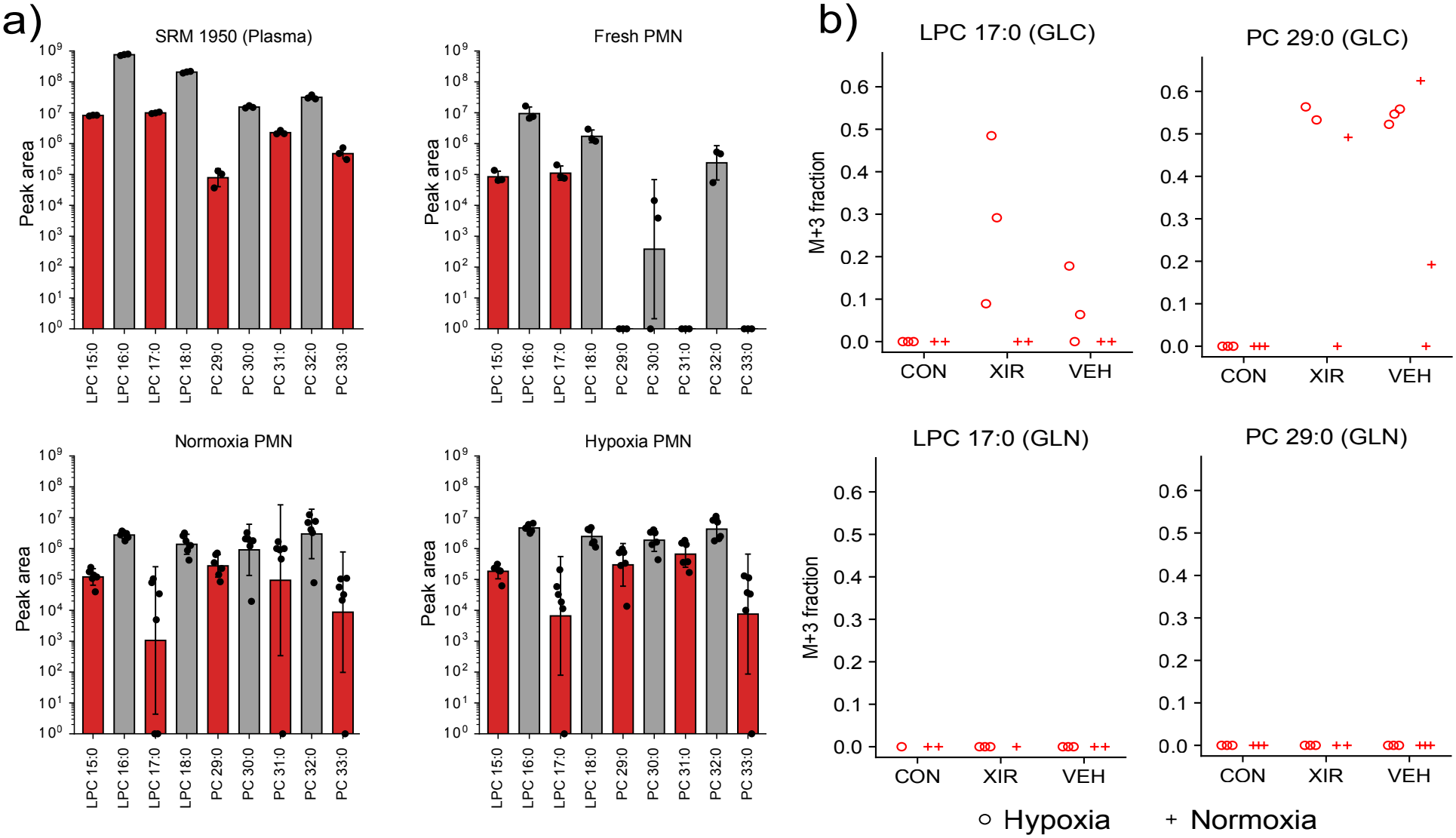
a) PC-ECFA and PC-OCFA content and synthesis in fresh venous blood PMNs and in PMNs incubated at hypoxia or normoxia conditions. Fresh PMNs were isolated from healthy donors (n=3) and subsequently split into two sets of experiments for normoxia and hypoxia (5% O_2_) incubation before extraction to determine PC-ECFA and PC-OCFA content (total of 6 observations across 3 donors for atmospheric-cultured cells). The PC-OCFA species are in red, whereas the PC-ECFA species are gray (PC 30:0 is rendered gray as the LC method is not expected to resolve PC 16:0/14:0 from PC 15:0/15:0; other even-chain PCs are assumed to be comprised of two ECFAs). Additionally, Standard Reference Material 1950 (SRM 1950) was used as a plasma reference control (n=3 technical replicate analyses shown). The LysoPC peak areas were averaged between two fully resolved peaks, a consistent pattern for all LysoPC species measured by this method. b) *Incorporation of ^13^C_6_-glucose but not ^13^C_5_-glutamine into OCFA-containing lipids in freshly isolated PMNs.* The M3 isotopologue (containing +3 ^13^C carbons) is shown for two representative lipids, LysoPC (17:0) and PC (29:0). In the case of LysoPC 17:0, data for the earlier eluting Peak 1 is shown. N=3 freshly isolated healthy donor PMNs were cultured in hypoxic (5% O_2_) or normoxic (room air) cultures for 10 h and given either ^13^C_6_-glucose (GLC) and standard glutamine, ^13^C_5_-glutamine (GLN) and standard glucose, or standard ^12^C-predominant forms of each nutrient, along with otherwise standard RPMI-1640. PMNs were treated with vehicle (VEH) or etomoxir (XIR) or were naïve to drug and vehicle (CON).

This metabolite source mapping analysis indicated that both bacterial and human cells contained PC-OCFAs detected in the CF sputum metabolome.

### Isotopic labeling experiments with potential FA precursors

As our experiments with PMNs were human primary cells and since PC-OCFAs were even detectible in plasma, it was unclear whether detected PC-OCFAs were synthesized by the PMNs or gained from dietary or microbial sources via tissues into the blood stream [20–23]. To better understand this, we cultured freshly isolated PMNs with ^13^C_6_-glucose and ^13^C_5_-glutamine, or U-^12^C controls, for 10 h. An M+3 signal was consistently detected in both PC-ECFAs and PC-OCFAs in PMNs cultured with ^13^C_6_-glucose, but not ^13^C_5_-glutamine (Fig. 3b and Supplementary Data). Etomoxir, an inhibitor of carnitine palmitoyltransferase, modestly increased glucose-derived labeling. This may be expected as etomoxir inhibits lipid catabolism and may slowdown overall lipid turnover, enabling more label to accrue. Notably, the effect of ^13^C6-glucose incorporation to M+3 was stronger for most lipids under conditions of hypoxia, which is consistent with the importance of hypoxia in altering PMN glucose metabolism [19]. In addition, for diacylated lipid species (e.g., PC 30:0), modest but detectible M+4 labeling was also evident (particularly for PCs 29:0, 30:0, 31:0, and 32:0), which could be explained by co-occurrence of M+3 uptake from glucose and natural ^13^C occurrence, which is more common in the larger lipids. Intriguingly, glucose-derived labeling in PC 33:0 was lower than other diacylated lipids despite similar total abundance. Despite evidence of ^13^C_6_-glucose uptake, lipid labeling in PMNs was consistent with glycerol backbone replacement, or trimethylation of PE lipids at the ethanolamine moiety to become PCs, not the actual FAs. OCFA and ECFA labeling would be expected to produce a wider range of labels in groups of +2 (based on acetyl groups), which was not observed. However, the M+3 isotopologue may be confounded by [M0-CH2+NH4] (+3.0109 Da vs. [M+H]), i.e. ammoniation of a closely related lipid with one fewer acyl carbon (+3.01005 Da). For OCFAs in particular, this potential confounder could arise from a closely related ECFA differing by a single CH_2_ group. However, because U-^12^C controls did not exhibit such labeling, we believe the influence of this confounder to be negligible. More detailed analysis of 13C labeling data is available in the supplementary dataset 1. Taken together, the results do not appear to support de novo OCFA synthesis in the PMN experiments and cannot rule out that mammalian cells may acquire OCFAs from exogenous sources (e.g., microbes).

## Discussion

This study’s primary aim was to determine the biochemical differences in sputum samples collected from pwCF taking ETI compared to those who were not. Surprisingly, using both classic biochemical measurements and comprehensive LC-MS/MS metabolomics of sputum samples, we found very little difference between the two treatment groups. Compounds that were differentially abundant were primarily the pharmaceuticals of ETI itself or their metabolic transformed products. Other metabolomic features that were differentially abundant between the two groups were mostly unknown compounds. This finding led to expanded analysis of the data with each subjects’ lung function, which had stronger trends than the ETI treatment status. Driving that trend was a positive association between the relative abundance of phosphocholine lipids containing OCFAs (primarily C15 and C17) and a contrasting negative correlation with traditional ECFA containing lipids, though not all PC-ECFAs. This novel finding led to further investigation of the source of these OCFAs in sputum, because most of the literature associates them with microbial activity or diet [20,21,23–27] .

In human cells, acetyl-CoA carboxylase converts acetyl-CoA into malonyl-CoA as the first step in fatty acid synthesis. Fatty acid synthase then extends this building carbon chain two-carbon units at a time to synthesize fatty acids for myriad cellular purposes [24]. Because the acetyl group of acetyl-CoA itself is a two-carbon unit and the growing chain built on this core is added two carbon units at a time, fatty acids in human cells synthesized in this manner contain an even number of carbons (preferentially C16, C18, C20, etc.). In this study, we found fatty acids in PC lipids with odd number of carbons C15 and C17 indicating their synthesis was sourced from another cellular pathway or different cell type altogether. Furthermore, these molecules were not rare, but at comparable levels to traditional ECFAs and significant component of the total sputum lipidome. The unexpected abundance of these compounds in CF sputum and their correlation with improved lung function led to the question of how they were being produced. It has long been known that bacteria can synthesize OCFAs by using propionyl-CoA (3-carbon unit) in place of acetyl-CoA due to their more promiscuous fatty acid synthesis machinery, particularly the enzyme FabH [20,23,24,28]. Though we cannot know from this study whether these molecules in sputum are sourced from bacteria, it was a possible explanation for their high abundance in sputum. This is somewhat paradoxical, however, because one would expect pwCF with the best lung function to have a lower bacterial load, although this was not measured in this study. Nevertheless, we investigated the production of these compounds by profiling a collection of CF bacterial isolates. The same PC-OCFAs detected in sputum were also found in cultures of these isolates, but only sporadically, and they did not map to a specific bacterial species or genus. We therefore investigated the presence and production of these molecules in diverse human airway cell types and some PC-OCFAs were detected, however, ^13^C labeling experiments did not provide strong evidence that PMNs synthesize these fatty acids *de novo*. When observed, ^13^C incorporation was greatly limited to the M+3 isotopologue for all lipids. Rather than indicate fatty acid labeling (which would be evident in multiple isotopologues due to repeated acetyl incorporation), this suggests either glycerol backbone and or headgroup labeling. Therefore, these PC-OCFAs are produced by bacteria and incorporated into the PC lipids of primary airway PMNs, but neither would likely explain their association with better lung function in CF sputum. Our remaining hypothesis then, is that these PC-OCFAs in sputum are representative of the gut-lung axis, because they have been known to be produced by the gut microbiome [20,23,27], but this will require further study.

Jiménez-Cepeda et al. [29] have previously shown that there is a positive association between dietary intake of pentadecanoic acid (C15:0) and lung function in patients with chronic obstructive pulmonary disease (COPD), but there is a paucity of literature regarding the same association in pwCF or any other chronic lung disease. Although the finding that OCFAs are correlated with lung health in this study and that of Jiménez-Cepeda et al. [29] does not provide evidence of causality, the two studies suggest that these molecules may be bioactive and could contribute to better lung health in chronic airway infections. In fact, pentadecanoic acid is known to have signaling properties and to be broadly beneficial to multiple organ systems [20,21,23,25,30], making it a candidate for use in alleviating chronic lung inflammation. Results from this study promote further exploration of the bioactivity and anti-inflammatory activity of OCFAs in chronic lung diseases.

The lack of difference between the total protein, DNA and amino acid concentrations, and global metabolome between ETI treatment groups was a surprising finding of this study. There are, however, trends in data that have been reported before, such as negative correlations between lung function and amino acid concentrations [31–34], lending support to the quality of the data analyzed here. Explanations for the biochemical similarity of sputum between treatment groups are likely multifactorial, but it remains particularly surprising because of the impact ETI has had on the lives and symptoms of pwCF. The drugs have been transformative for those eligible for treatment, driving increases in lung function and BMI and a decrease in sputum production and bacterial infectious load [5,6,16,35–38]. How then, could such a dramatically impactful therapeutic have limited effects on the thousands of biomolecules measured in sputum? One important factor that may explain this is the phenomenon of survivor’s bias [39–41]. In fact, pwCF on ETI may create a sort of inverse survivorship bias, where one cannot sample those who receive the greatest benefit of therapy for study because they no longer produce sputum. This study explicitly used sputum to profile biochemical differences between ETI groups, it is therefore possible, that our data is bias to those able to produce a sample, which comprises a population for whom ETI had a lesser impact on their sputum biochemistry. There are many other possible explanations for this lack of difference with ETI, including the cross-sectional nature of our study, where there is highly varied intra-individual sputum metabolome to begin with [42], and its relatively limited sample size. Regardless of the explanation, this study points to a continued need to study pwCF on ETI. Even though many have had significant improvements in lung function and symptoms of CF, classic signatures of pathophysiology of the era before CFTR modulators continues to be found in this study and others [16] .

## Acknowledgements

We would like to acknowledge funding from the National Institute of Allergy and Infectious Diseases grant # R01AI145925 awarded to PI Quinn. We would also like to acknowledge funding from the Michigan State University and Corewell Health Alliance grant program award #IP00672326.

## Data Availability

All four LC-MS runs for the metabolomics data in this study are available from GNPS MassIVE at XXXXXXX. The molecular networking jobs on GNPS2 are available here: HILIC negative: https://gnps2.org/status?task=7b0948b39393405686dfb469df00658f; HILIC positive: https://gnps2.org/status?task=6650d5acccd746a49fb426027dad9836; reverse phase positive: https://gnps2.org/status?task=bab0b42431af40c28d05e8967cbae381; reverse phase negative: https://gnps2.org/status?task=32425422a02645d3ae5f76cbbf0b1575

