## Supplementary Data for "Odd-Chain Fatty Acids In The Cystic Fibrosis Sputum Metabolome Correlate With Better Lung Function Independently Of Cftr Modulators"

Table S1 - Individual Subjects Metadata

| # Samples | # Subjects |
| --- | --- |
| 1 | 48 |
| 2 | 12 |
| 3 | 4 |
| 4 | 1 |

Table S2 – Top 60 ranked variables of importance from ETI status RF classification based on mean decrease in Gini.

| **FeatureID_mz_RT_annotation** | **MeanDecreaseGini** |
| --- | --- |
| X10506_436.196032465691_1.2073838_N.A | 1.32176249 |
| X9536_616.251716192504_1.0698094_N.A | 0.73070959 |
| X17128_596.224335585139_2.48649_DehydroElexacaftor | 0.65466592 |
| X17974_439.195067920667_2.6969814_N.A | 0.63305355 |
| X11958_584.226155658372_1.4396616_Elexacaftor Related | 0.62335836 |
| X9085_602.235997860618_1.0278606_N.A | 0.4763353 |
| X13231_598.241332457907_1.6560333_Elaxacaftor | 0.46801039 |
| X13153_636.196322530835_1.6384714_N.A | 0.43302226 |
| X13173_1217.45758415265_1.6361454_N.A | 0.35051971 |
| X7433_535.168661813768_0.8710046_N.A | 0.34537981 |
| X9175_519.173202479497_1.0018097_N.A | 0.33354816 |
| X12083_606.208127307022_1.4613831_N.A | 0.32047517 |
| X26330_397.221584605764_4.165658_N.A | 0.28696566 |
| X7431_552.195375483429_0.8714491_N.A | 0.27519112 |
| X9634_489.163705907575_1.0779395_N.A | 0.24749585 |
| X10533_458.179120454024_1.214709_N.A | 0.23194845 |
| X73252_825.732442992869_14.353891_N.A | 0.2206971 |
| X37598_783.420125315903_6.832745_N.A | 0.21141663 |
| X13258_1099.52464483688_1.6600372_Elexacaftor Related | 0.20846489 |
| X7241_557.150748441695_0.8653657_N.A | 0.20619702 |
| X7615_566.247303553292_0.8787598_N.A | 0.18715716 |
| X12096_409.211900902617_1.4618963_N.A | 0.18677356 |
| X11860_337.154315510618_1.4277534_N.A | 0.18356246 |
| X25748_413.324225836529_4.0375156_N.A | 0.1825195 |
| X32857_918.476897414833_5.423036_N.A | 0.18210026 |
| X11938_998.417459824098_1.4405218_N.A | 0.18005378 |
| X84361_900.802751133637_16.31052_N.A | 0.17663271 |
| X35440_807.417450654513_6.17164_N.A | 0.16135282 |
| X5631_697.222770905193_0.72510743_N.A | 0.15026875 |
| X7312_409.211859336314_0.8648249_N.A | 0.14590421 |
| X37473_754.545148398644_6.8096566_N.A | 0.14539143 |
| X7907_823.415121719836_0.9010798_N.A | 0.14257459 |
| X7398_559.145201875617_0.8703195_N.A | 0.14220909 |
| X7654_521.188437252037_0.8796015_N.A | 0.13886139 |
| X11899_1199.39379728628_1.4308448_N.A | 0.1373875 |
| X37616_805.4016057636_6.833996_N.A | 0.1373163 |
| X7388_578.210153178341_0.86803156_N.A | 0.13699316 |
| X8005_407.195622590239_0.9098755_N.A | 0.13234871 |
| X78215_821.663986163124_14.971247_N.A | 0.13028527 |
| X37221_757.403116619806_6.7281456_N.A | 0.12903189 |
| X33163_805.403081080276_5.4491715_N.A | 0.12539999 |
| X7356_353.149411013745_0.8575396_N.A | 0.12374618 |
| X29662_468.442471424589_4.642935_N.A | 0.12084295 |
| X6588_425.135488794892_0.8069148_N.A | 0.11912206 |
| X21244_1290.62981333863_3.368378_N.A | 0.11696052 |
| X5949_599.141279957771_0.7460375_N.A | 0.11447319 |
| X38688_647.443062977887_7.213495_N.A | 0.11358457 |
| X61390_627.534810725561_12.648861_N.A | 0.1084589 |
| X6980_387.179352806784_0.824778_N.A | 0.10810087 |
| X5732_663.263793204941_0.73050535_N.A | 0.10674612 |
| X7385_580.226179697126_0.86813337_N.A | 0.10612452 |
| X9029_955.357713274668_1.0201495_N.A | 0.10593742 |
| X35073_1126.70263921473_6.032391_N.A | 0.10558367 |
| X9809_547.16755130112_1.09136_N.A | 0.10341248 |
| X12134_622.180707651459_1.4642365_N.A | 0.10266656 |
| X13568_1075.52538474647_1.7140326_N.A | 0.09954839 |
| X7142_431.193626735668_0.8493895_N.A | 0.0991487 |
| X37607_828.47666343788_6.833078_N.A | 0.09896336 |
| X11849_393.21701073658_1.4267132_Ivacaftor.VX.770. | 0.09864872 |

Table S3 – Top 60 ranked variables of importance from ETI status RF classification based on mean increase in node purity (INP).

| **FeatureID_mz_RT_annotation** | **INP** | **Spearman rho** | **p-value** | **BH q-value** | **Direction** |
| --- | --- | --- | --- | --- | --- |
| X50281_720.552953311813_9.760483_PC.15.0.16.0....M.H...C39H79N1O8P1 | 1706.8337 | 0.574 | 1.71E-08 | 1.07E-04 | Positive |
| X78104_829.707517977296_14.953106_N.A | 834.822971 | -0.529 | 3.25E-07 | 2.89E-04 | Negative |
| X47329_706.53749468826_8.894738_Spectral.Match.to.1.2.Dipentadecanoyl.sn.glycero.3.phosphocholine.from.NIST14 | 678.17024 | 0.532 | 2.78E-07 | 2.89E-04 | Positive |
| X40047_814.631452193996_7.5432215_N.A | 606.942963 | -0.459 | 1.47E-05 | 1.99E-03 | Negative |
| X11881_286.273799373039_1.4297856_N.A | 561.373784 | 0.470 | 8.57E-06 | 1.40E-03 | Positive |
| X27110_604.398403816282_4.2877765_N.A | 554.894492 | -0.498 | 1.90E-06 | 6.45E-04 | Negative |
| X48193_706.537085538595_9.165705_Spectral.Match.to.1.2.Dipentadecanoyl.sn.glycero.3.phosphocholine.from.NIST14 | 539.586914 | 0.551 | 8.30E-08 | 1.75E-04 | Positive |
| X1899_566.223217741304_0.63631904_N.A | 529.291382 | -0.436 | 4.21E-05 | 3.45E-03 | Negative |
| X21084_355.368514244829_3.3504245_N.A | 527.228784 | 0.142 | 2.03E-01 | 3.82E-01 | Positive |
| X50816_746.569325091018_9.910507_Spectral.Match.to.1.Hexadecyl.2.9Z.octadecenoyl.sn.glycero.3.phosphocholine.from.NIST14 | 500.585301 | 0.452 | 2.01E-05 | 2.26E-03 | Positive |
| X56440_812.615165933_11.420551_PC.18.0.20.3....M.H...C46H87N1O8P1 | 471.205035 | -0.492 | 2.65E-06 | 6.87E-04 | Negative |
| X14106_264.268256852258_1.7989974_N.A | 470.469811 | 0.284 | 9.71E-03 | 7.49E-02 | Positive |
| X48010_1409.10873001389_9.1050205_N.A | 457.207739 | 0.439 | 3.68E-05 | 3.23E-03 | Positive |
| X40881_838.630592965692_7.7378893_PC.18.0.22.4....M.H...C48H89N1O8P1 | 418.499486 | -0.467 | 9.82E-06 | 1.54E-03 | Negative |
| X65834_870.695012784029_13.391479_PC.18.1.24.1....M.H...C50H97N1O8P1 | 391.900072 | -0.490 | 3.05E-06 | 7.09E-04 | Negative |
| X48212_710.545005005367_9.17088_N.A | 390.046656 | 0.532 | 2.69E-07 | 2.89E-04 | Positive |
| X55942_786.600674951712_11.273758_Spectral.Match.to.1.Stearoyl.2.linoleoyl.sn.glycero.3.phosphocholine.from.NIST14 | 387.616985 | -0.494 | 2.40E-06 | 6.80E-04 | Negative |
| X50227_1478.12340044397_9.729635_N.A | 381.771211 | 0.513 | 8.17E-07 | 3.84E-04 | Positive |
| X55940_202.177818332286_11.2719345_N.A | 349.181013 | -0.451 | 2.10E-05 | 2.26E-03 | Negative |
| X68357_650.644561046922_13.7141075_N.A | 348.175413 | -0.509 | 1.03E-06 | 4.00E-04 | Negative |
| X48176_709.544581761827_9.168292_N.A | 333.903901 | 0.550 | 8.41E-08 | 1.75E-04 | Positive |
| X48167_1412.07220957118_9.161798_N.A | 319.98171 | 0.481 | 4.82E-06 | 9.09E-04 | Positive |
| X15495_518.321443037815_2.0958228_N.A | 308.226803 | 0.236 | 3.27E-02 | 1.50E-01 | Positive |
| X52435_792.580307917697_10.270821_N.A | 300.509345 | 0.452 | 1.99E-05 | 2.26E-03 | Positive |
| X74347_1004.78810471423_14.454285_N.A | 297.70562 | 0.514 | 7.69E-07 | 3.84E-04 | Positive |
| X56821_748.584990036041_11.547956_PC.16.0.17.0....M.H...C41H83N1O8P1 | 290.96057 | 0.532 | 2.64E-07 | 2.89E-04 | Positive |
| X12903_566.32100982482_1.5934922_N.A | 287.191653 | 0.150 | 1.80E-01 | 3.58E-01 | Positive |
| X7262_414.300831383571_0.86182356_N.A | 254.764681 | -0.477 | 6.00E-06 | 1.10E-03 | Negative |
| X14128_252.268386994615_1.7970335_N.A | 235.033026 | 0.316 | 3.83E-03 | 4.20E-02 | Positive |
| X19091_541.334288761559_2.9775734_N.A | 233.358949 | 0.213 | 5.52E-02 | 1.99E-01 | Positive |
| X45588_721.575093401321_8.537885_N.A | 232.491382 | -0.272 | 1.35E-02 | 9.04E-02 | Negative |
| X34408_480.442643870449_5.824615_N.A | 225.367151 | -0.520 | 5.60E-07 | 3.84E-04 | Negative |
| X54018_846.636072519497_10.667298_N.A | 202.195984 | -0.445 | 2.81E-05 | 2.69E-03 | Negative |
| X43020_812.540476511314_8.083724_N.A | 198.308653 | 0.513 | 8.20E-07 | 3.84E-04 | Positive |
| X48015_1410.10942723339_9.103238_N.A | 180.240825 | 0.450 | 2.22E-05 | 2.26E-03 | Positive |
| X58975_814.630279467688_12.181205_PC.18.1.20.1....M.H...C46H89N1O8P1 | 177.989671 | -0.454 | 1.82E-05 | 2.19E-03 | Negative |
| X77678_1032.81575042232_14.895066_N.A | 174.288458 | 0.501 | 1.60E-06 | 5.87E-04 | Positive |
| X27035_704.486454689499_4.2955303_N.A | 169.373042 | -0.452 | 2.04E-05 | 2.26E-03 | Negative |
| X30629_490.426018707093_4.865525_alpha.TOCHOPHERYL.ACETATE | 162.545942 | 0.166 | 1.37E-01 | 3.12E-01 | Positive |
| X28443_836.603662069351_4.4429297_PC.18.0.22.5....M.H...C48H87N1O8P1 | 162.230525 | -0.463 | 1.20E-05 | 1.78E-03 | Negative |
| X45091_740.519855781368_8.465683_N.A | 159.750838 | 0.428 | 6.03E-05 | 4.27E-03 | Positive |
| X17097_510.356075744818_2.4777787_Spectral.Match.to.1.Heptadecanoyl.sn.glycero.3.phosphocholine.from.NIST14 | 153.43989 | 0.361 | 8.64E-04 | 1.86E-02 | Positive |
| X74575_682.611703587147_14.477009_N.A | 152.706337 | -0.434 | 4.54E-05 | 3.59E-03 | Negative |
| X46421_794.509485227248_8.729612_N.A | 148.348497 | 0.292 | 7.78E-03 | 6.55E-02 | Positive |
| X40731_802.598821700076_7.6810713_N.A | 148.006346 | -0.455 | 1.73E-05 | 2.19E-03 | Negative |
| X58018_864.647888619699_11.960331_N.A | 147.285561 | -0.512 | 8.64E-07 | 3.84E-04 | Negative |
| X41627_804.61168647857_7.9037_N.A | 146.625924 | -0.384 | 3.67E-04 | 1.33E-02 | Negative |
| X42998_817.497382394945_8.091055_N.A | 145.570162 | 0.492 | 2.63E-06 | 6.87E-04 | Positive |
| X68461_864.677208143717_13.691574_N.A | 140.793477 | -0.497 | 2.05E-06 | 6.45E-04 | Negative |
| X38875_802.595288379995_7.2688036_N.A | 137.425225 | -0.481 | 4.77E-06 | 9.09E-04 | Negative |
| X32564_866.591244800436_5.4065614_N.A | 136.33614 | -0.438 | 3.86E-05 | 3.30E-03 | Negative |
| X38905_782.495675757903_7.2805023_N.A | 131.755668 | 0.174 | 1.17E-01 | 2.90E-01 | Positive |
| X14080_282.27889558281_1.8012756_Spectral.Match.to.N.Tetracosenoyl.4.sphingenine.from.NIST14 | 131.6876 | 0.365 | 7.53E-04 | 1.71E-02 | Positive |
| X33997_774.565014737197_5.6004114_N.A | 128.502407 | -0.367 | 6.87E-04 | 1.67E-02 | Negative |
| X3080_582.2368585462_0.66188866_N.A | 118.391797 | -0.444 | 2.98E-05 | 2.77E-03 | Negative |
| X3542_560.255155318203_0.6745776_N.A | 116.321177 | -0.415 | 1.05E-04 | 6.17E-03 | Negative |
| X76339_994.783895427699_14.718503_N.A | 114.62671 | 0.324 | 3.02E-03 | 3.68E-02 | Positive |
| X64689_648.629285062373_13.172698_N.A | 113.011821 | -0.283 | 1.01E-02 | 7.71E-02 | Negative |
| X15299_526.395151808468_2.0515637_N.A | 112.967884 | -0.065 | 5.62E-01 | 6.99E-01 | Negative |

Table S4. Linear mixed effects model results of all tested PCs with FEV_1_%_pred_.

| **Lipid** | **95% CI low** | **95% CI high** | **z** | **p-value** | **BH q-value** | **Direction** |
| --- | --- | --- | --- | --- | --- | --- |
| PC15.0_16.0 | 2.84 | 12.67 | 3.09 | 2.00E-03 | 3.67E-03 | Positive |
| PC16.2_20.0 | -11.80 | -0.51 | -2.14 | 3.25E-02 | 3.58E-02 | Negative |
| PC15.0_15.0 | 2.66 | 13.09 | 2.96 | 3.08E-03 | 4.84E-03 | Positive |
| PC18.0_20.3 | -12.07 | -2.04 | -2.76 | 5.83E-03 | 7.12E-03 | Negative |
| PC18.1_24.1 | -12.24 | -3.15 | -3.32 | 9.02E-04 | 2.39E-03 | Negative |
| PC18.0_18.2 | -12.23 | -3.24 | -3.37 | 7.50E-04 | 2.39E-03 | Negative |
| OddChainC17 | 4.85 | 14.21 | 3.99 | 6.66E-05 | 7.33E-04 | Positive |
| PC16.0_17.0 | 3.31 | 13.25 | 3.27 | 1.08E-03 | 2.39E-03 | Positive |
| PC18.1_20.1 | -11.76 | -2.01 | -2.77 | 5.63E-03 | 7.12E-03 | Negative |
| PC17.0 | 3.26 | 12.00 | 3.42 | 6.22E-04 | 2.39E-03 | Positive |
| PC14.0_15.0 | 0.15 | 10.46 | 2.02 | 4.35E-02 | 4.35E-02 | Positive |

Table S5. **Bacterial isolates used in analysis.** All isolates grown for LC/MS lipidomics analysis. Table includes isolate ID, scientific name, clinical source, whether the patient was on ETI during collection of sputum, and growth conditions throughout the experiment. All bacterial isolates were recovered and grown from their respective glycerol freezer stock, except in the case of 14an, which was recovered from previously struck plates in lieu of available freezer stocks.

| **Isolate ID** | **Organism** | **ETI Status** | **patient ID** | **Growth conditions** |
| --- | --- | --- | --- | --- |
| 1an | *Limosilactobacillus fermentum* | ETI | SH004 | anaerobic, RCM plates at 37° C |
| 2 | *Streptococcus salivarius* | ETI | SH004 | aerobic, RCM plates at 37° C |
| 3 | *Staphylococcus epidermidis* | ETI | SH004 | aerobic, MSA plates at 37° C |
| 3an | *Staphylococcus epidermidis* | ETI | SH004 | anaerobic, MSA plates at 37° C |
| 4 | *Pseudomonas aeruginosa* | ETI | SH004 | aerobic, PIA plates at 37° C |
| 5 | *Achromobacter ruhlandii* | N ETI | SH001 | aerobic, RCM plates at 37° C |
| 5an | *Limosilactobacillus fermentum* | ETI | SH004 | anaerobic, RCM plates at 37° C |
| 6 | *Staphylococus aureus* | N ETI | SH001 | aerobic, MSA plates at 37° C |
| 6an | *Staphylococcus epidermidis* | ETI | SH004 | anaerobic, MSA plates at 37° C |
| 7an | *Staphylococcus epidermidis* | ETI | SH004 | anaerobic, MSA plates at 37° C |
| 8 | *Staphylococcus aureus* | N ETI | SH001 | aerobic, MSA plates at 37° C |
| 9 | *Staphylococcus aureus* | N ETI | SH001 | aerobic, MSA plates at 37° C |
| 9an | *Granulicatella adiacens* | N ETI | SH001 | anaerobic, RCM plates at 37° C |
| 10 | *Staphylococcus aureus* | N ETI | SH002 | aerobic, MSA plates at 37° C |
| 11 | *Staphylococcus aureus* | No ETI | SH002 | aerobic, MSA plates at 37° C |
| 11an | *Veillonella atypica* | No ETI | SH002 | anaerobic, RCM plates at 37° C |
| 12an | *Veillonella atypica* | No ETI | SH002 | anaerobic, RCM plates at 37° C |
| 13 | *Staphylococcus aureus* | No ETI | SH002 | aerobic, MSA plates at 37° C |
| 13an | *Streptococcus australis* | ETI | SH007 | anaerobic, RCM plates at 37° C |
| 14an | *Streptococcus oralis* | No ETI | SH002 | anaerobic, RCM plates at 37° C |
| 15 | *Pseudomonas aeruginosa* | ETI | SH007 | aerobic, PIA plates at 37° C |
| 15an | *Streptococcus oralis* | No ETI | SH002 | anaerobic, RCM plates at 37° C |
| 16 | *Staphylococcus aureus* | ETI | SH007 | aerobic, MSA plates at 37° C |
| 16an | *Veillonella dispar* | ETI | SH007 | anaerobic, RCM plates at 37° C |
| 17 | *Staphylococcus aureus* | ETI | SH007 | aerobic, MSA plates at 37° C |
| 20 | *Staphylococcus aureus* | ETI | SH009 | aerobic, MSA plates at 37° C |
| 20.2 | *Staphylococcus aureus* | ETI | SH009 | aerobic, MSA plates at 37° C |
| 23 | *Streptococcus sanguinis* | ETI | SH009 | aerobic, RCM plates at 37° C |
| 24 | *Staphylococcus aureus* | ETI | SH009 | aerobic, MSA plates at 37° C |
| 26 | *Streptococcus gordonii* | ETI | SH010 | aerobic, RCM plates at 37° C |
| 27 | *Achromobacter denitrificans* | ETI | SH009 | aerobic, RCM plates at 37° C |

**Supplemental Figures.**

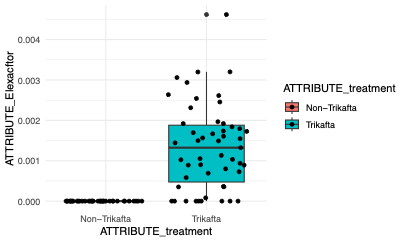

Figure S1. Elexacaftor abundance in sputum of pwCF in this study by treatment group.

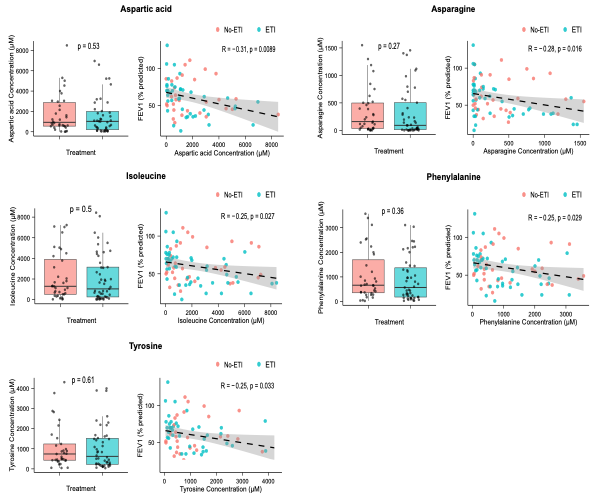

Figure S2. Correlation between sputum amino acid concentrations and lung function in cystic fibrosis patients. Scatter plots showing negative correlation between aspartic acid, asparagine, isoleucine, phenylalanine, and tyrosine concentrations and FEV (% predicted) in ETI and non-ETI groups. Dashed lines represent linear regression fits, with shaded areas indicating 95% confidence intervals. Correlation coefficient (R) and p- values are shown.

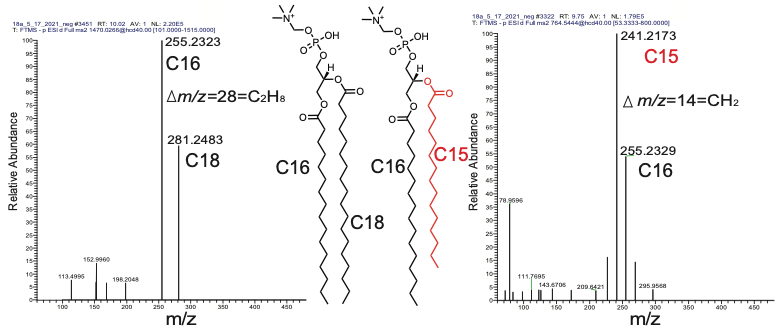

Figure S3. Negative mode MS/MS spectral analysis of PC-OCFA 15:0/16:0 showing the fatty acid fragmentation verifying that one of the acyl chains in the lipid has an odd number of carbons, though it cannot be know if this is on the sn-1 or sn-2 position.
