## Supplementary Dataset 1 for "Odd-Chain Fatty Acids In The Cystic Fibrosis Sputum Metabolome Correlate With Better Lung Function Independently Of Cftr Modulators"

***Supplementary File 1.***

***Isotope tracing of PC lipids in neutrophils containing ECFAs and OCFAs.***

These data correspond to the summarized data in Figure 3b and provide data for each of the lipids in detail. LPCs, which produce two peaks in our LC method, are represented as each peak individually and designated as “Peak 1” (earlier eluting) or “Peak 2” (later eluting) accordingly. When fewer than three data points are depicted per group, this reflects one or more missing values resulting from failure to detect sufficient signal in the mass spectrum.

**Consistent Abbreviations:**

“CON” denotes treatment-naïve cells (no drug or media vehicle). CON samples can be used to gauge the natural abundance pattern that should be expected of these lipids, and deviations from CON indicate ^13^C uptake from labeled nutrients.

“GLC” denotes glucose, which was U-^13^C for vehicle and etomoxir conditions, and natural abundance for naïve controls.

“GLN” denotes to glutamine, which was U-^13^C for vehicle and etomoxir conditions, and natural abundance for naïve controls.

“HYPO” denotes cells cultured in 5% O_2_.

“NORM” denotes cells cultured in room air.

“VEH” denotes cells treated with media vehicle.

“XIR” denotes cells treated with 4 µM etomoxir, a carnitine palmitoyltransferase inhibitor.

**LPC 16:0 (Peak 1)**

Result: M3 isotopologue enrichment is evident with U-^13^C-glucose treatment and is modestly enhanced by hypoxia and etomoxir.

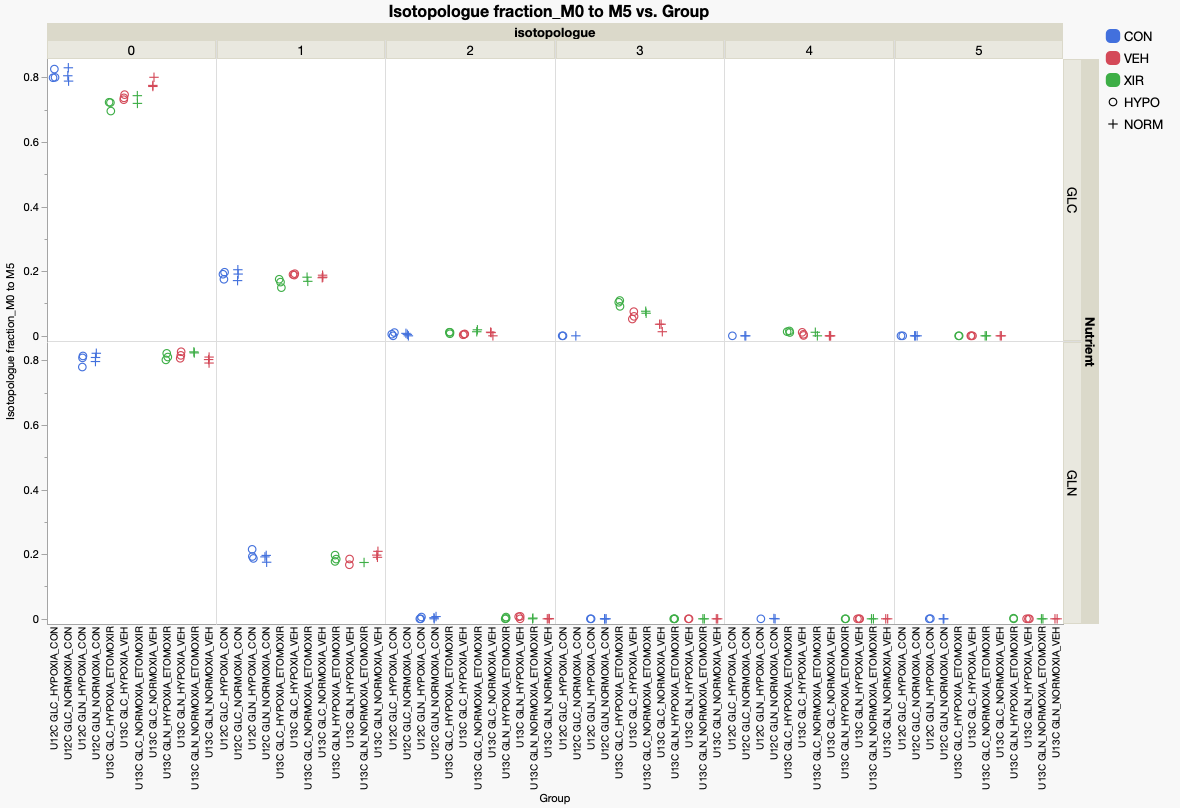

**LPC 16:0 (Peak 2)**

Result: M3 isotopologue enrichment is evident with U-^13^C-glucose treatment and is modestly enhanced by hypoxia and etomoxir.

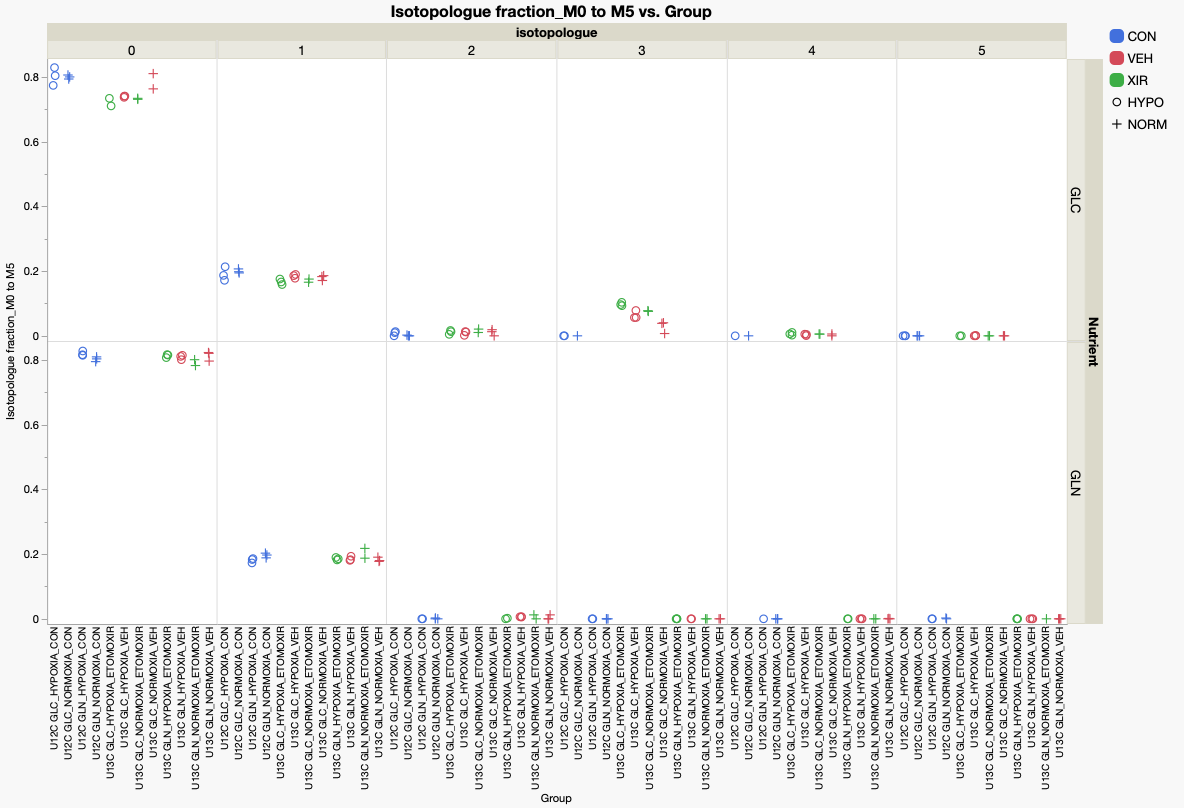

**LPC 18:0 (Peak 1)**

Result: M3 isotopologue enrichment is evident with U-^13^C-glucose treatment and is modestly enhanced by hypoxia and etomoxir.

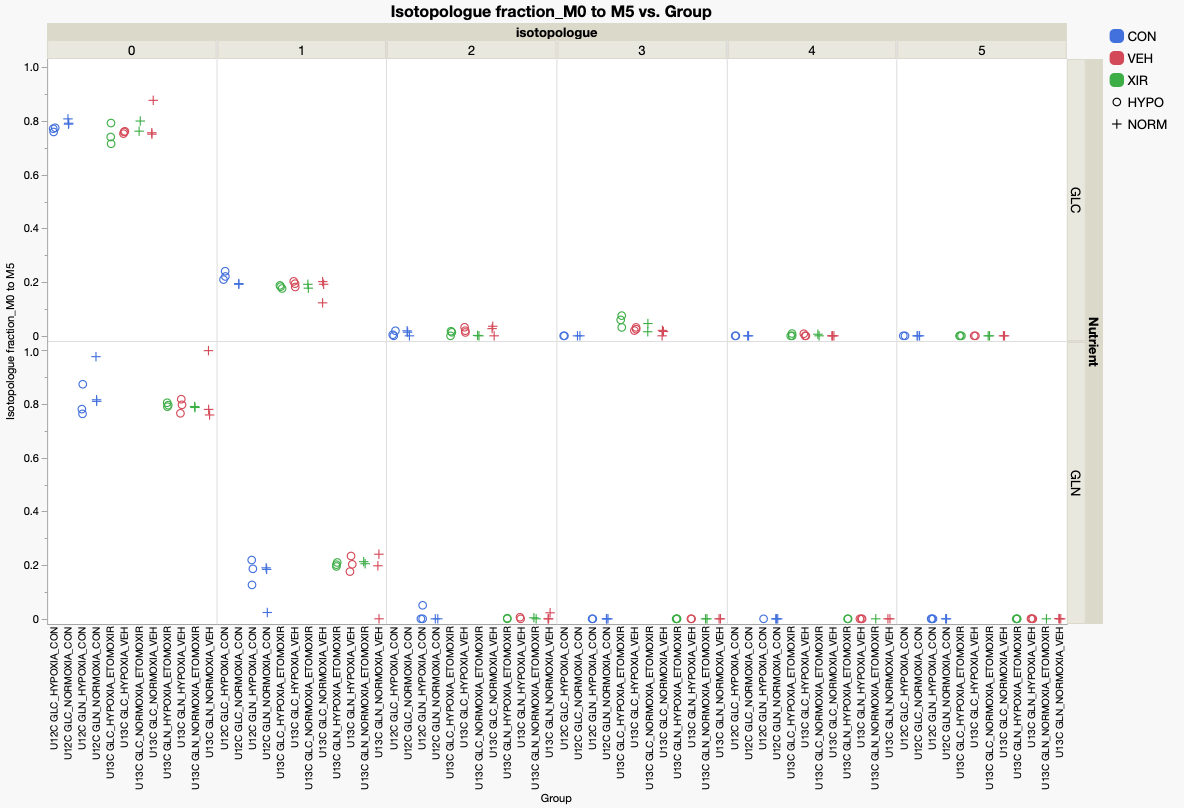

**LPC 18:0 (Peak 2)**

Result: M3 isotopologue enrichment is evident with U-^13^C-glucose treatment and is modestly enhanced by hypoxia and etomoxir.

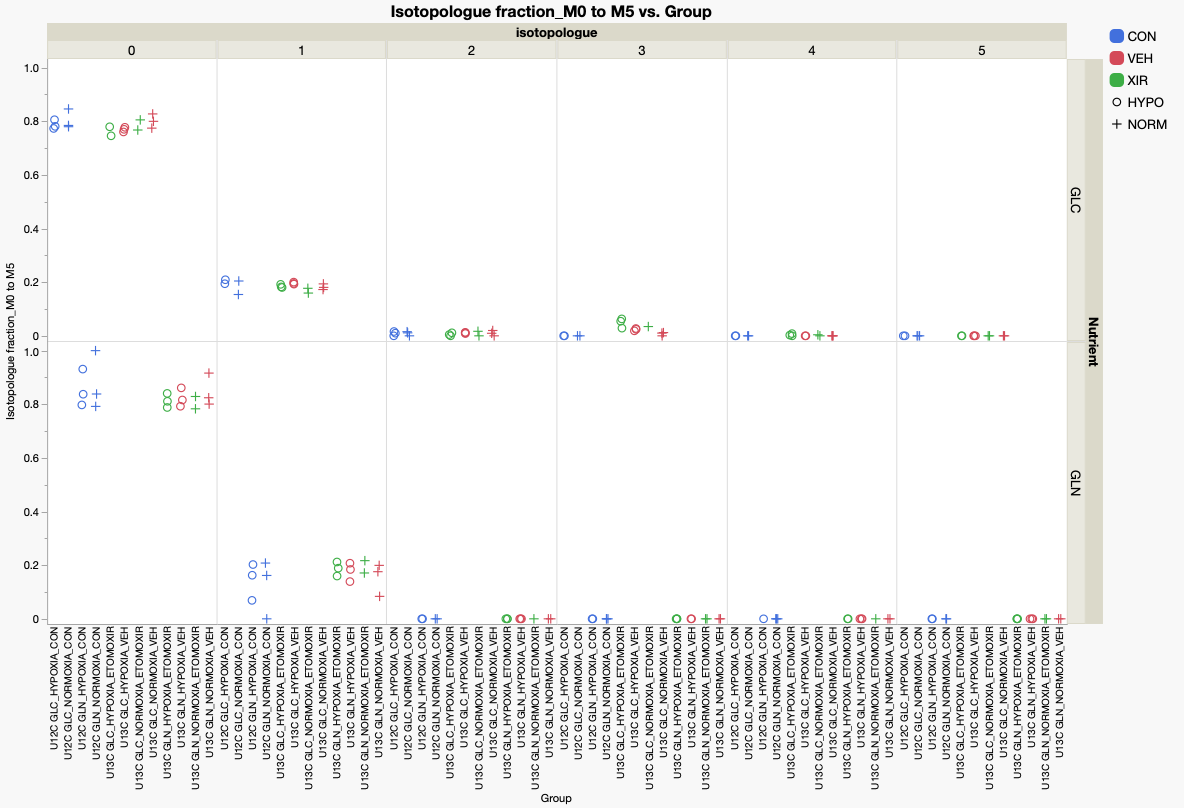

**LPC 15:0 (Peak 1)**

Result: M3 isotopologue enrichment is evident with U-^13^C-glucose treatment, but only under conditions of hypoxia and etomoxir treatment.

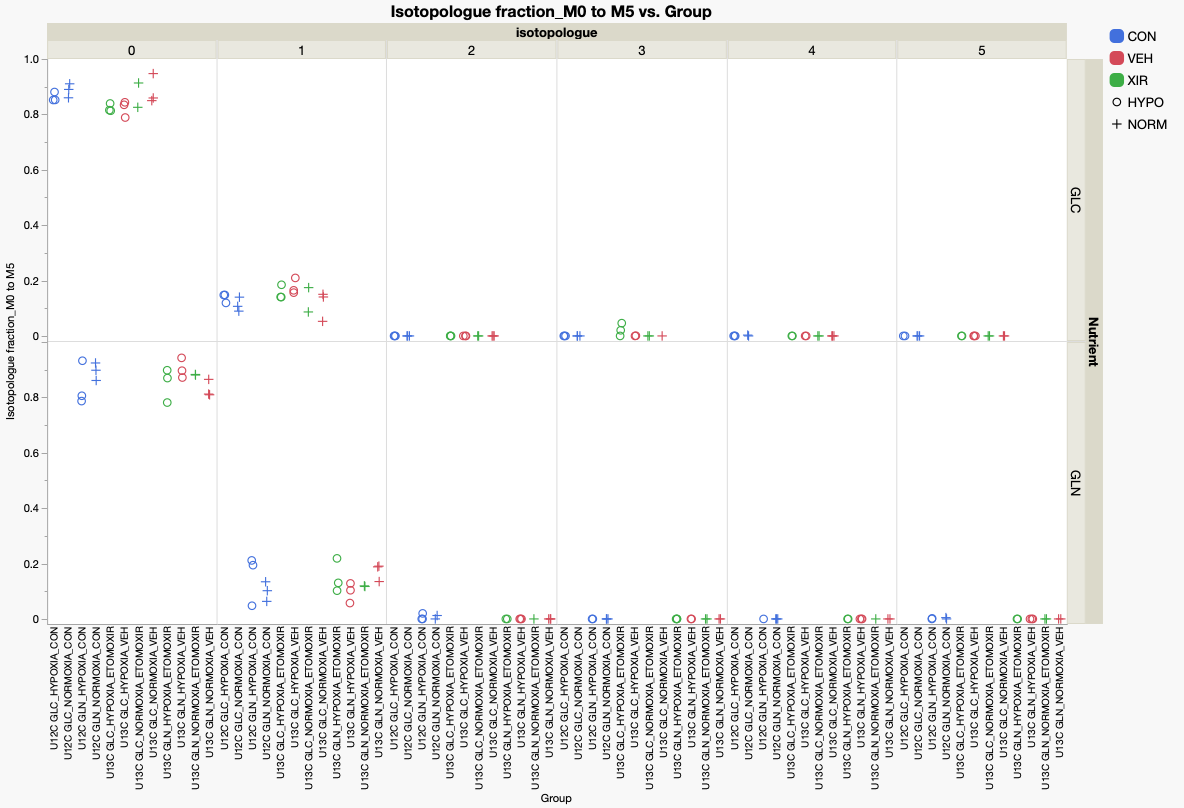

**LPC 15:0 (Peak 2)**

Result: M3 isotopologue enrichment is evident in some samples treated with U-^13^C-glucose (1 hypoxia-etomoxir, 1 normoxia-etomoxir, 1 normoxia-vehicle).

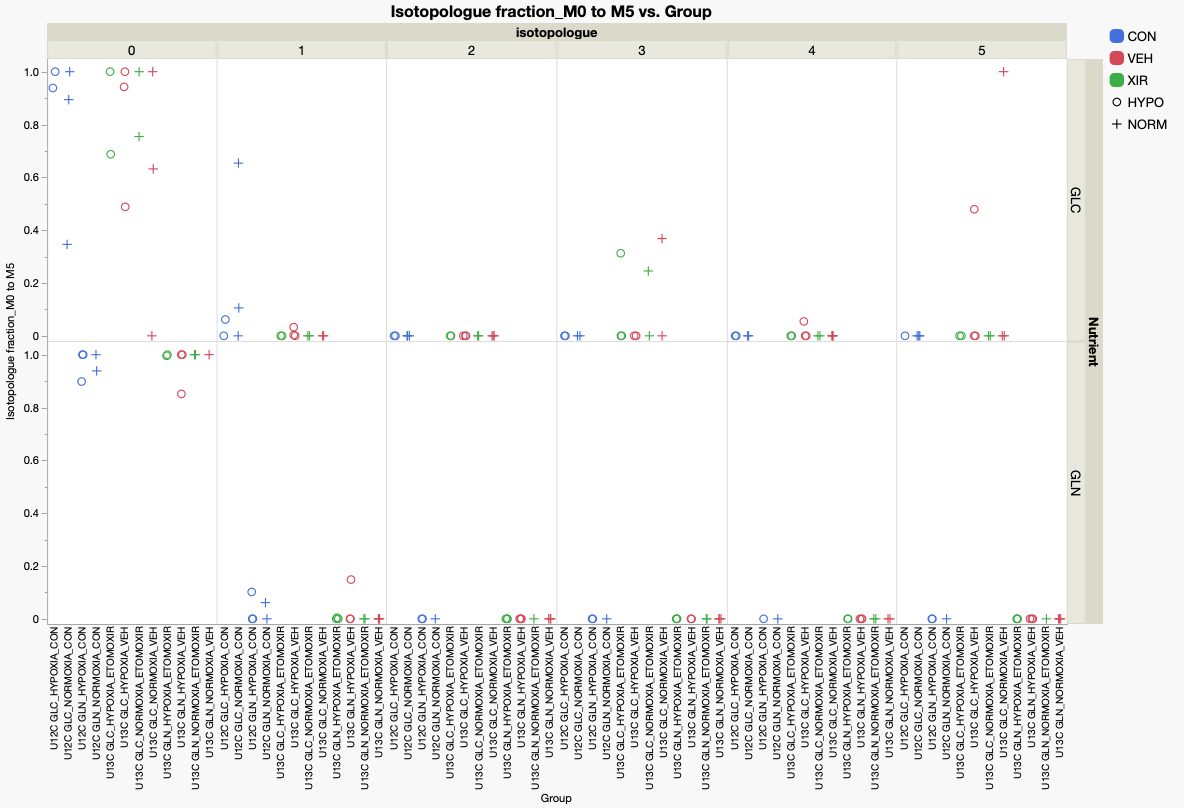

**LPC 17:0 (Peak 1)**

Result: M3 isotopologue enrichment is evident with U-^13^C-glucose treatment only in hypoxia-cultured cells and enhanced by etomoxir.

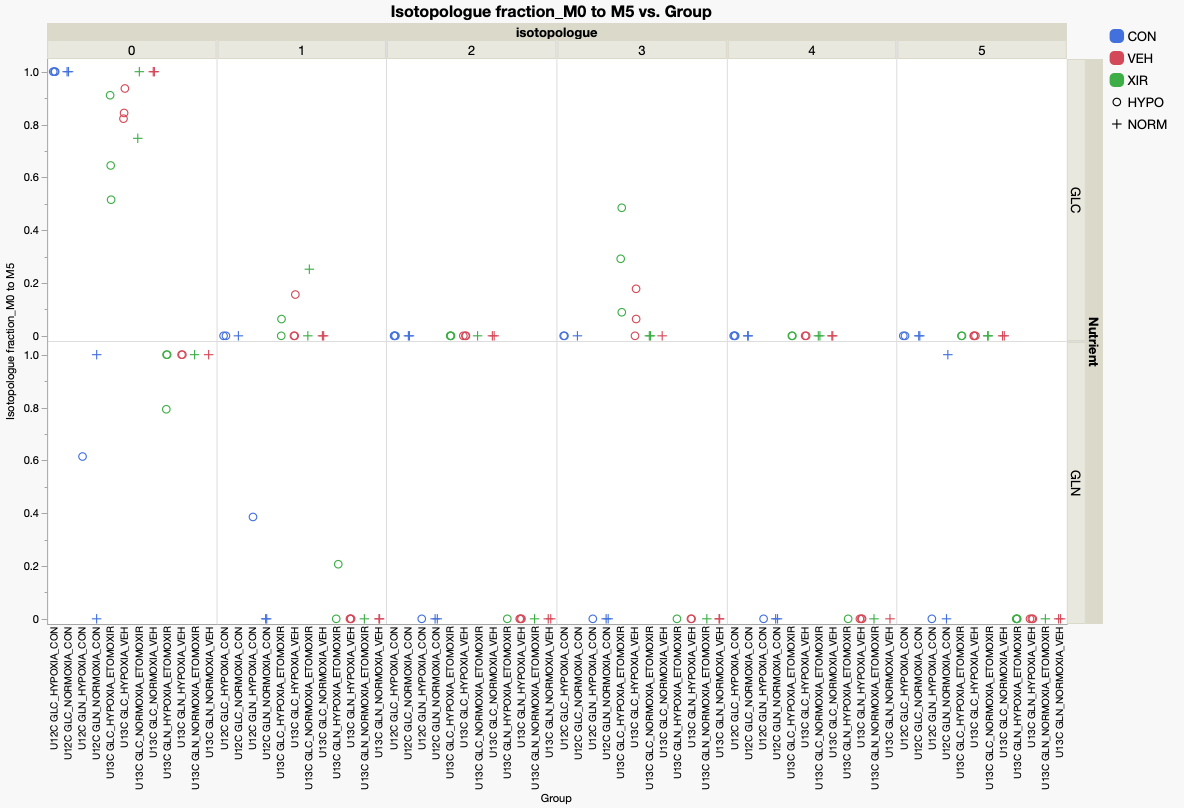

**LPC 17:0 (Peak 2)**

Result: M3 isotopologue enrichment is evident with U-^13^C-glucose treatment almost only in hypoxia-cultured cells (labeling detected in 1 normoxia-etomoxir sample) and enhanced by etomoxir.

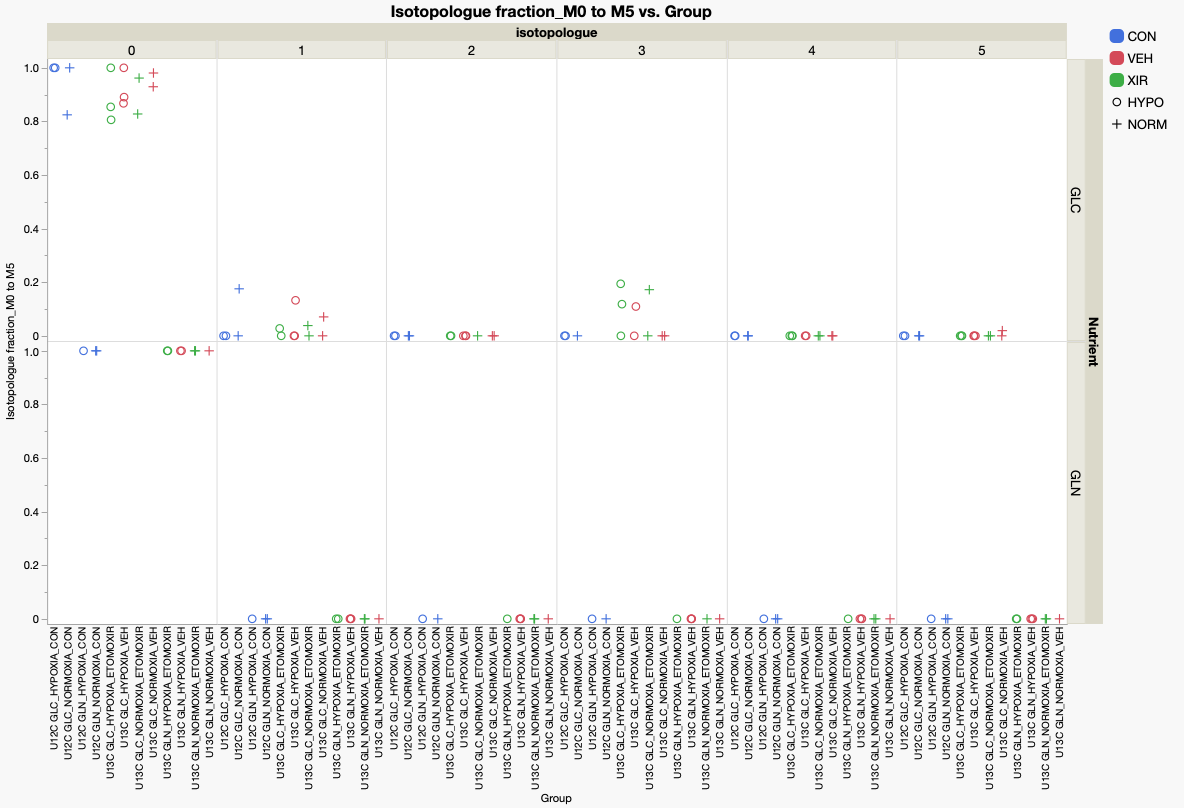

**PC 30:0**

Result: M3 isotopologue enrichment is evident with U-^13^C-glucose treatment and is modestly enhanced by hypoxia. M4 isotopologue shows a similar trend that could reflect natural ^13^C incorporation co-occurring with the M3 enrichment.

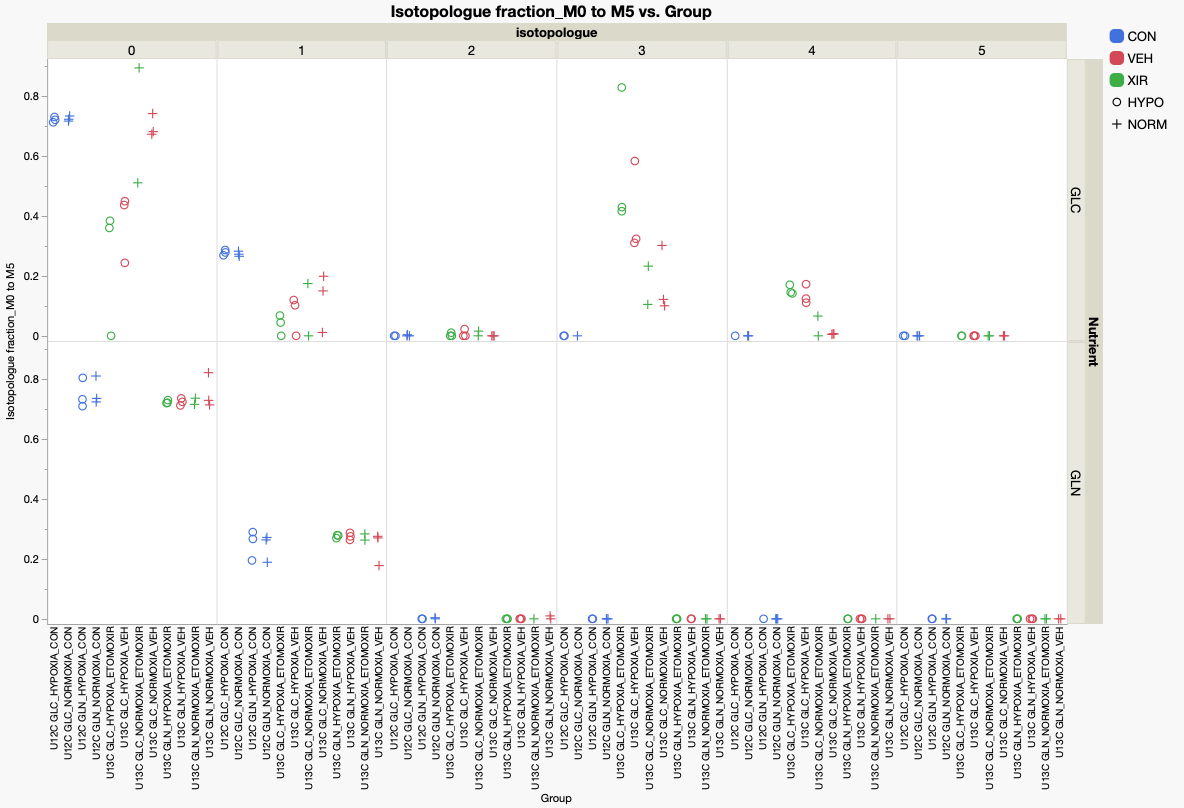

**PC 32:0**

Result: M3 isotopologue enrichment is evident with U-^13^C-glucose treatment and is modestly enhanced by hypoxia. M4 isotopologue shows a similar trend that could reflect natural ^13^C incorporation co-occurring with the M3 enrichment.
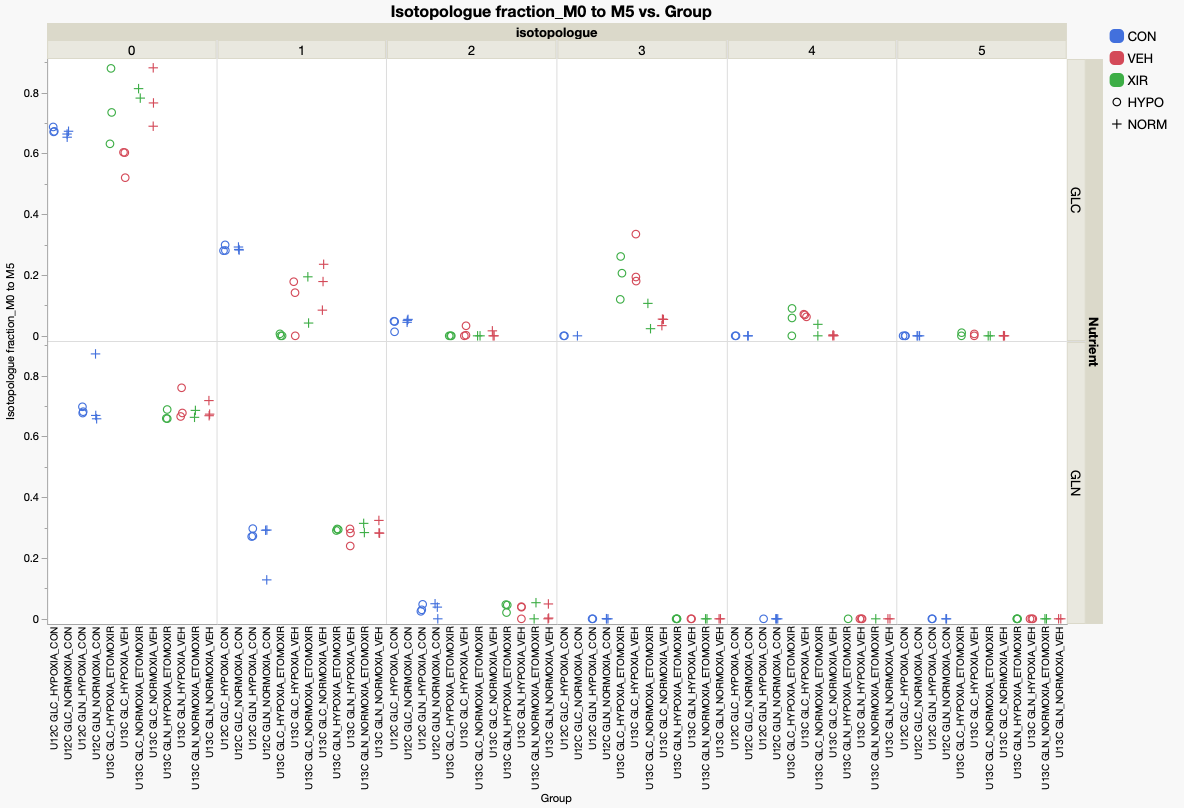

**PC 29:0**

Result: M3 isotopologue enrichment is evident with U-^13^C-glucose treatment and is modestly enhanced by hypoxia. M4 isotopologue shows a similar trend that could reflect natural ^13^C incorporation co-occurring with the M3 enrichment.

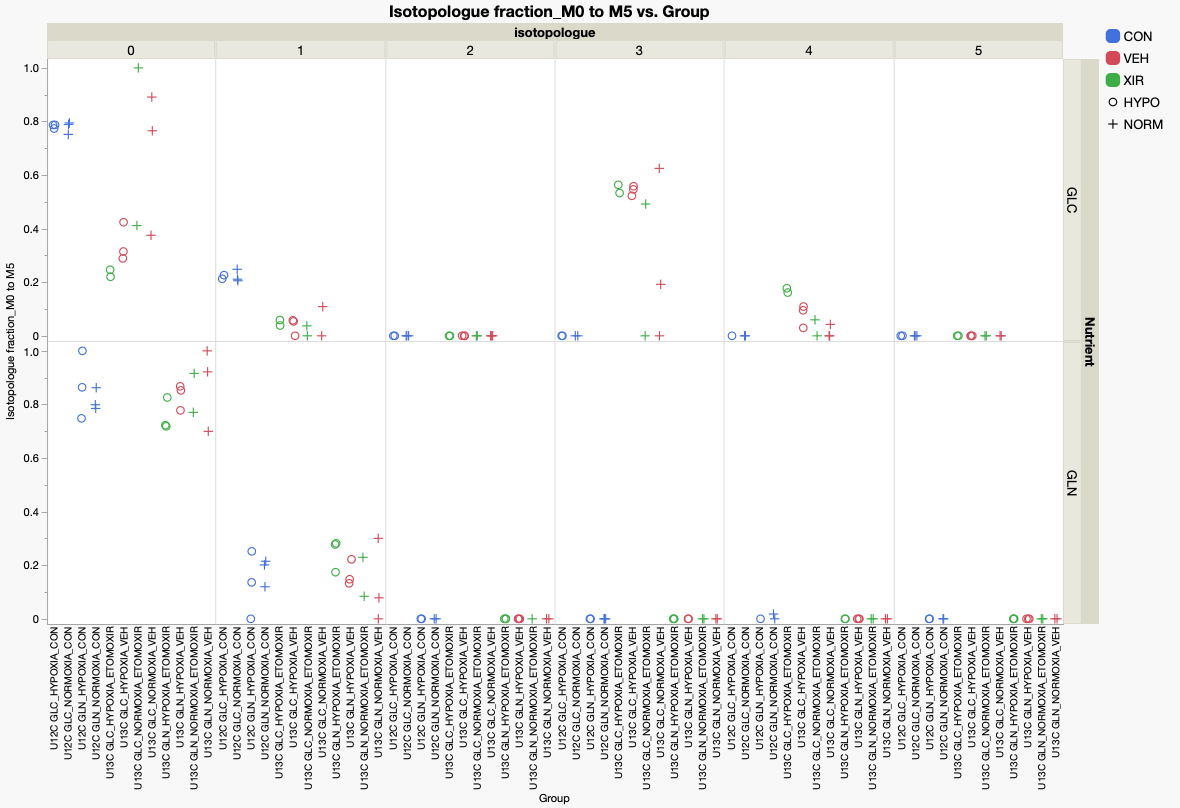

**PC 31:0**

Result: M3 isotopologue enrichment is evident with U-^13^C-glucose treatment and is modestly enhanced by hypoxia. M4 isotopologue shows a similar trend that could reflect natural ^13^C incorporation co-occurring with the M3 enrichment.
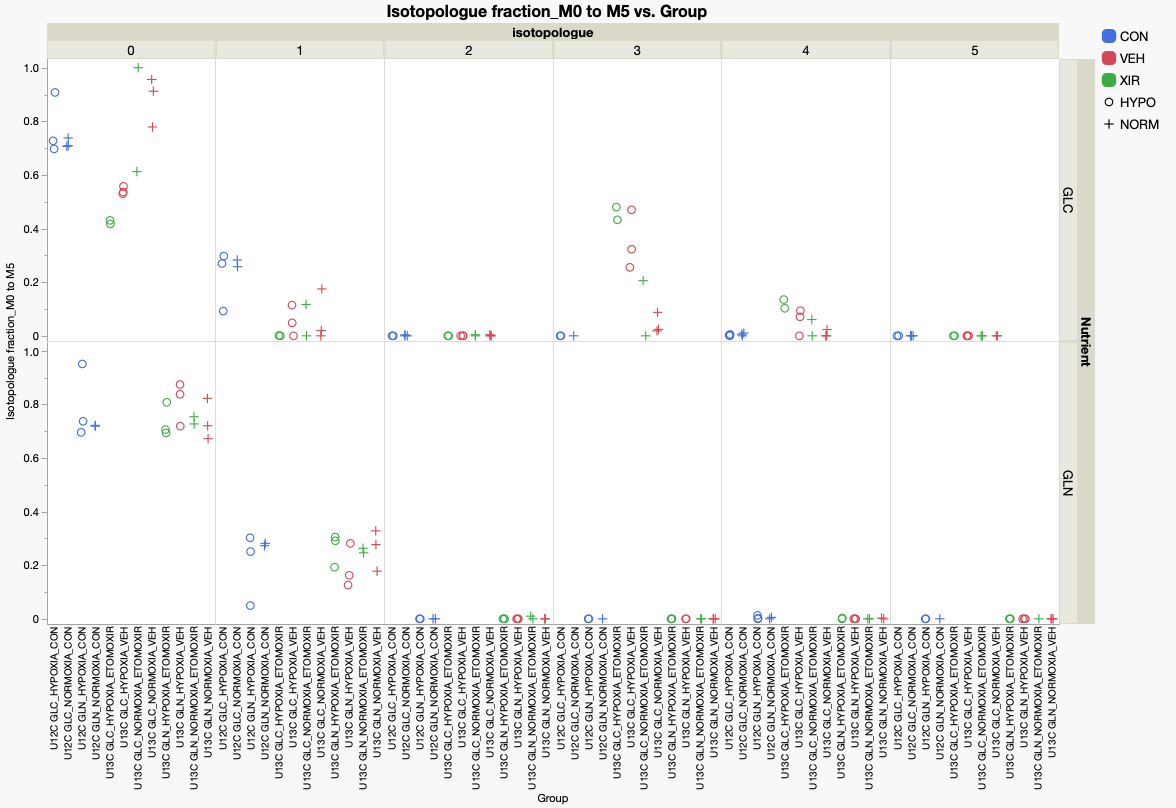

**PC 33:0**

Result: Many missing values. Glucose-derived M3 and M4 isotopologue enrichment remains evident for hypoxia/vehicle-cultured cells.

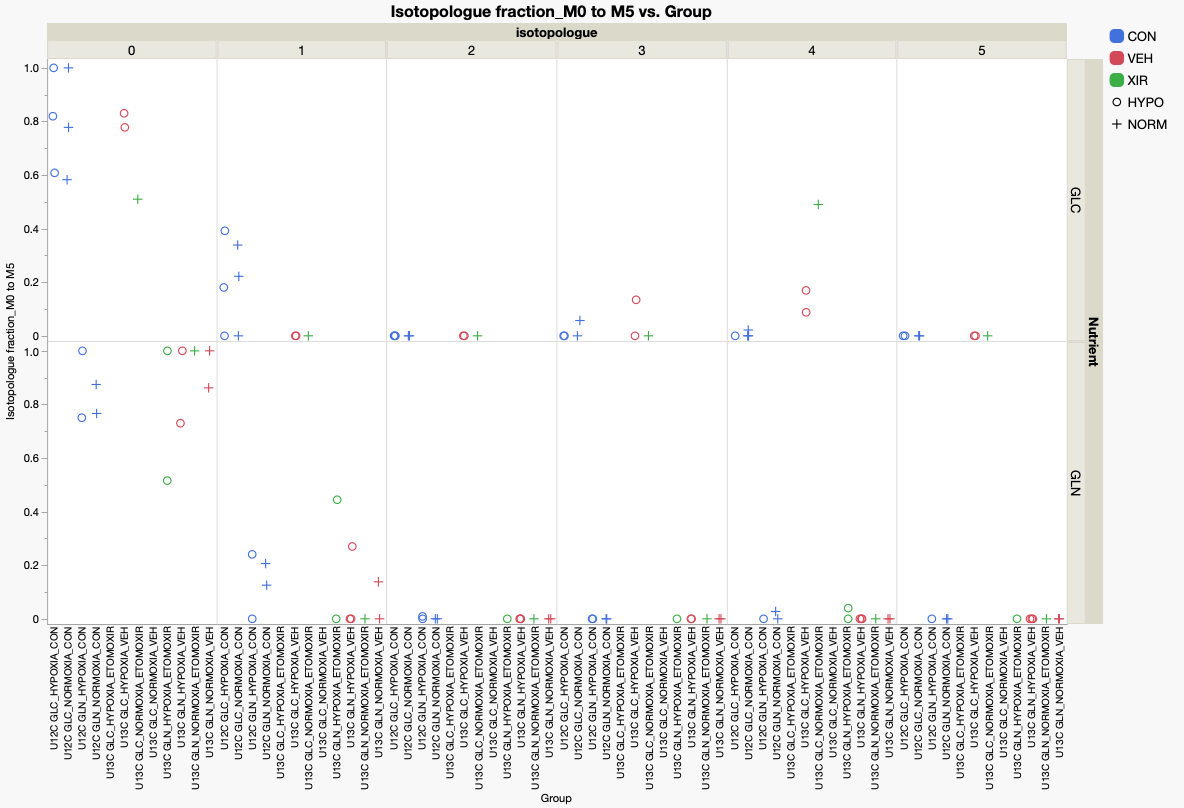
